# A progeria mutation in BAF protects neurons against polyQ aggregation

**DOI:** 10.64898/2026.12.04.771421

**Authors:** Adrián Fragoso-Luna, Andrea del Valle Carranza, Anita G. Fernandez, María Luque-Jiménez, Jesús Fernández-Abascal, Cristina Ayuso, Marion Kennel, Colin Morris, Bente Wohlert, Patricia de la Cruz Ruiz, Antonio Miranda-Vizuete, María de los Ángeles Ortega de la Torre, Rafael P. Vázquez-Manrique, Peter Askjaer

## Abstract

Progerias are rare genetic syndromes that cause accelerated aging that starts in early childhood. Patients suffer from typical problems linked to aging, such as osteoporosis, atherosclerosis, lipodystrophy, and hair loss. However, they show no indication of neurodegeneration, a classical hallmark of aging. Here, we report resistance to the accumulation of Huntington’s disease and Joseph-Machado ataxia-related protein aggregates in a *Caenorhabditis elegans* model of Néstor-Guillermo progeria syndrome. The frequency of protein aggregates was reduced in neurons, accompanied by an improvement in motility and mechanosensation. Genes involved in lysosome biogenesis and proteostasis were deregulated in neurons and endolysosomal trafficking and lysosome abundance were altered in nematodes and human patient fibroblasts. These data suggest that proteostasis could be altered in progeroid neurons, thus preventing accumulation of polyQ-containing aggregates.

## Main Text

Aging is the greatest risk factor for neurodegenerative disorders, such as Alzheimer’s disease, Parkinson’s disease, and Huntington’s disease (*1, 2*). A hallmark shared by many neurodegenerative diseases, including rarer disorders such as Huntington’s disease, is the aggregation of misfolded proteins, which disrupts cellular homeostasis. In some cases, pathogenic variants cause proteins to adopt aberrant structures or become aggregation-prone, triggering stress responses that may culminate in irreversible damage or cell death. This points to a failure of proteostasis, the network of chaperones, the ubiquitin–proteasome system, and autophagy that maintains protein synthesis, folding, and clearance. Similarly, because proteostasis capacity declines with age, long-lived post-mitotic neurons are particularly vulnerable to proteotoxic stress.

With a low prevalence, the aging process is dramatically accelerated. Hutchinson-Gilford progeria syndrome (HGPS) is most frequently caused by a de novo mutation in the *LMNA* gene, leading to the expression of an aberrant variant of lamin A called progerin, which interferes with nuclear envelope organization and function (*3, 4*). Lamins are intermediate filaments that form a protein meshwork underlying and interacting with the inner nuclear membrane (INM). Néstor-Guillermo progeria syndrome (NGPS) is caused by an alanine-to-threonine substitution at position 12 in Barrier to Autointegration Factor (BAF), which is also associated with the nuclear envelope through direct binding to lamins and LEM domain-containing INM proteins (*5*). Lamins, BAF, and INM proteins associate mainly with transcriptionally silent heterochromatin, forming lamina-associated domains (LADs) that typically span 100-1000s of kilobases located close to the nuclear periphery (*6, 7*). LADs are enriched for repressive histone modifications and repetitive DNA elements, although active genes are also found in LADs. Interactions of lamins and INM proteins with the genome are mainly through chromatin-associated factors, including heterochromatin protein 1 (HP1), lamina-associated polypeptide 2 (LAP2), and transcription factors, although BAF can also bind DNA directly (*8*).

HGPS and NGPS share clinical features, including growth retardation, loss of subcutaneous fat, thin or atrophic skin, small jaw, joint stiffness, and osteoporosis. Patients with HGPS also suffer from cardiovascular defects, especially atherosclerosis, leading to heart attacks and strokes, as well as pronounced hair loss, whereas patients with NGPS have severe skeletal complications, including scoliosis, fractures, and bone deformities. However, cognitive decline, which is associated with aging, has not been reported in these progeroid syndromes. This raised the question of whether, paradoxically, progeria may confer neuroprotection. We tested this idea in a *C. elegans* NGPS model (*9*) by examining the accumulation of protein aggregates in neurons and behavior. We found that in nematodes expressing polyQ-containing proteins, the number of aggregates was significantly reduced in neurons of NGPS mutants, but not in muscle or intestinal cells. Importantly, the mutation in BAF also prevented motility and sensory defects in models representing Machado-Joseph ataxia syndrome and Huntington’s disease.

### *baf-1(G12T)* reduces polyQ aggregates in neurons

Neurodegeneration caused by the accumulation of aggregates formed by metastable proteins has been widely studied in *C. elegans* (*10*). To determine whether a progeria-causing mutation affects aggregate accumulation, we took advantage of available tools based on polyglutamine (polyQ) expansions fused to fluorescent proteins. We first evaluated the number of aggregates in a model of Machado-Joseph ataxia (also known as spinocerebellar ataxia 3; SCA3) expressing ataxin-3 containing a polyQ expansion of 130 Q residues fused to yellow fluorescent protein (YFP) under control of the pan-neuronal *rgef-1* promoter (*11*). This model induces frequent protein aggregation, and we observed a median of 68 aggregates in control young adult hermaphrodites (day 1 adult [24 hours post-L4]; average 72.6). The NGPS *baf-1(G12T)* mutation reduced protein aggregation by more than two-fold to a median value of 33 aggregates per animal (Fig. 1A; average 33.3). To validate this observation, we also combined the *baf-1(G12T)* mutant with a transgene expressing 40 Q residues fused to YFP from the *rgef-1* promoter (*12*). We observed a median of 3 aggregates in the ventral nerve cord of control young adult hermaphrodites (day 1 adults; average 2.64) and a significant reduction to only 1 aggregate per *baf-1(G12T)* mutant at the same stage (Fig. 1A; average 1.06). Real-time, quantitative PCR experiments found no difference in expression of the two transgenes *in baf-1(G12T)* mutants, arguing that the decline in abundance of aggregates was not due to lower expression of the polyQ transgenes (fig. S1A).

**Fig 1.**
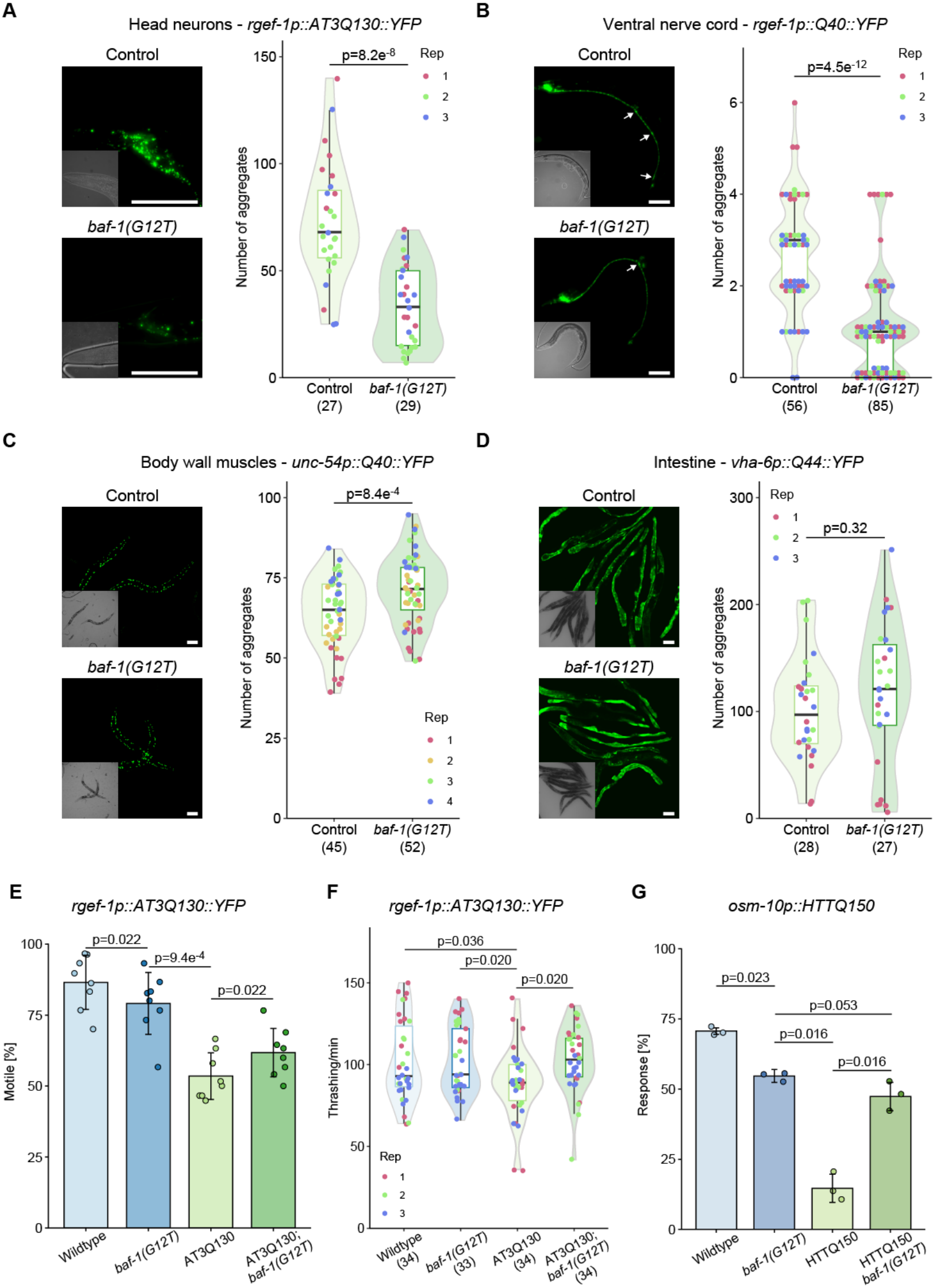
*baf-1(G12T)* mutants are resistant to protein aggregation in neurons. (**A**-**D**) Number of fluorescent protein aggregates in neurons (**A**-**B**), muscle (**C**), and intestine (**D**) produced by the transgenes *rgef-1p::AT3Q130::YFP* (**A**), *rgef-1p::Q40::YFP* (**B**), *unc-54p::Q40::YFP* (**C**), and *vha-6p::Q44::YFP* (**D**). Animals were raised at 25°C and observed on day 1 (**B**-**C**), day 2 (**A**), or day 5 (**D**) of adulthood. Representative micrographs are shown next to the graphs. Arrows in (**A**) indicate protein aggregates in the ventral nerve cord. Scale bars 100 µm. (**E**) Percentage of motile animals on day 2 of adulthood. Each dot represents an independent biological replica with 30 hermaphrodites. (**F**) Thrashing activity on day 4 of adulthood. (**G**) Percentage of animals that responded to gentle nose touch on day 4 of adulthood. Each dot represents an independent biological replica with ≥10 hermaphrodites. In violin plots, each dot represents an individual, color-coded according to independent biological replicates. The median is shown as a thick line; box limits are 25th and 75th percentiles; whiskers denote 1.5 times the interquartile range. Total numbers of observed animals are indicated in brackets. In bar plots, bar height represents mean; error bars represent SD. P-values from Wilcoxon rank sum test with continuity correction (**A**), two-sided t-tests (**B**-**D**) and paired t-tests adjusted for multiple comparison with Benjamini & Hochberg method (**E**-**F**). Only selected comparisons in **E**-**G** are shown.

Next, we investigated whether the reduction in polyQ protein aggregation in neurons was recapitulated in other tissues. We first analyzed the number of Q40::YFP aggregates in muscles (*13*) and found a mild, but significant increase in *baf-1(G12T)* mutants (median 65 aggregates in control day 1 adult hermaphrodites versus 71.5 aggregates in *baf-1(G12T)* mutants (Fig. 1C). The variability in Q44::YFP protein aggregation in the intestine (*14*) was quite high, and no significant difference was observed between the control and *baf-1(G12T)* animals (Fig. 1D; median 97 and 121 aggregates per animal, respectively). These experiments led us to conclude that the NGPS mutation protects against polyQ-induced protein aggregation, specifically in neurons.

### *baf-1(G12T)* mitigates motility and behavioral defects

Neurodegeneration is often accompanied by motility and cognitive decline, which in polyQ-related pathologies, such as Machado-Joseph ataxia and Huntington’s disease, can be severe (2). The ataxin3 transgene introduced above (*AT3Q130::YFP*) was reported to impair motility in *C. elegans* (*11*). We quantified motility by observing the percentage of animals that moved out of a 1-cm-diameter circle during 2 minutes in search of food. In both day 1 and day 2 adult hermaphrodites, the *AT3Q130::YFP* transgene caused a significant reduction in motility: on day 1, average motility was reduced by 24% (fig. S1B), whereas on day 2, the reduction was 38% (Fig. 1E). The NGPS mutation had no impact on motility when compared with wild-type animals on day 1 of adulthood (fig. S1B), whereas a modest decrease of 9% was observed on day 2 (Fig. 1E). Strikingly, when the *baf-1(G12T)* allele was introduced into animals expressing the *AT3Q130::YFP* transgene, a significant improvement in motility was observed in day 2 adults (Fig. 1E; 16% increase in average motility). To validate this observation, we measured thrashing of day 4 adults in liquid media. In this assay, the effect of *AT3Q130::YFP* expression had a more modest, but still significant effect, causing a 13% reduction in average motility (Fig. 1F). Importantly, the negative effect of *AT3Q130::YFP* expression was completely suppressed when combined with the *baf-1(G12T)* allele (Fig. 1F). The *baf-1(G12T)* allele also improved chemotaxis in animals expressing the *AT3Q130::YFP* transgene (fig. S1C).

Next, we examined whether *baf-1(G12T)* has a neuroprotective role in a *C. elegans* model of Huntington’s disease. This model co-expresses the N-terminus of the human huntingtin protein fused to 150 Q residues together with OSM-10::GFP, both controlled by an *osm-10* promoter fragment, which is active in the sensory neurons ASH, ASI, PHA, and PHB (*15*). The combination of the two transgenes causes neurodegeneration and eventually the death of these neurons, making animals unresponsive to gentle stimuli (“nose touch”). Compared to wild type animals, the *HTT::Q150* and *osm-10::GFP* transgenes caused a dramatic decrease in responsiveness both on day 1 of adulthood (fig. S1D; 81.7% and 30.7% response; 62% decrease) and on day 4 (Fig 1G; 70.7% and 14.7% response; 79% decrease). Similarly to the observation with the Machado-Joseph ataxia above, the *baf-1(G12T)* reversed the detrimental effect of the *HTT::Q150* and *osm-10::GFP* transgenes by partially restoring responsiveness on day 1 (fig. S1D; 40.0% response) and day 4 of adulthood (Fig. 1G; 47.3% response). Based on the results with two independent models of polyQ-based neuronal disfunction, we concluded that the *baf-1(G12T)* mutation mitigates polyQ-induced motility and behavioral defects.

### The mitochondrial UPR is stimulated in NGPS worms

Accumulation of aggregated polyQ-containing proteins causes stress on cellular organelles, including the endoplasmic reticulum (ER) and mitochondria (*2, 16*). However, mild activation of organellar stress responses can be beneficial, a phenomenon referred to as hormesis, and direct evidence links ER hormesis to reduced polyglutamine aggregation(*17–19*). Because activation of the unfolded protein response in the ER and mitochondria (UPR^ER^ and UPR^mt^, respectively) reduces the accumulation of polyQ proteins in *C. elegans* (*20–23*), we speculated that the *baf-1(G12T)* mutation might protect against the detrimental effects of polyQ protein expression by stimulating the UPR.

We first evaluated the expression of *hsp-4* (heat shock protein 4; orthologous to human HSPA5) as a readout of UPR^ER^, using a strain tagged endogenously with mNeonGreen (mNG). Comparing fluorescent intensities in day 1 adult hermaphrodites revealed a reduction of 22% in *baf-1(G12T)* mutants, suggesting that the UPR^ER^ was not activated by the NGPS mutation (Fig. 2A). In contrast, the expression of a transcriptional UPR^mt^ reporter based on *hsp-6p::GFP* (heat shock protein 6; orthologous to human HSPA9) (*24*) was significantly higher in *baf-1(G12T)* mutants under several growth conditions. When raised at 20°C and 25°C, mean fluorescence increased by 13% and 44% in *baf-1(G12T)* mutants, respectively (fig. S2A; Fig 2B). Changing the food source to *Escherichia coli* HT115, which contains higher vitamin B12 levels than standard *E. coli* OP50, exacerbated the effects of the *baf-1(G12T)* allele by increasing *hsp-6p::GFP* expression 72-94% compared to control animals (fig. S2B-C). Thus, the UPR^mt^, but not the UPR^ER^, is stimulated by the NGPS mutation in *C. elegans* in the absence of additional stressors.

**Fig 2.**
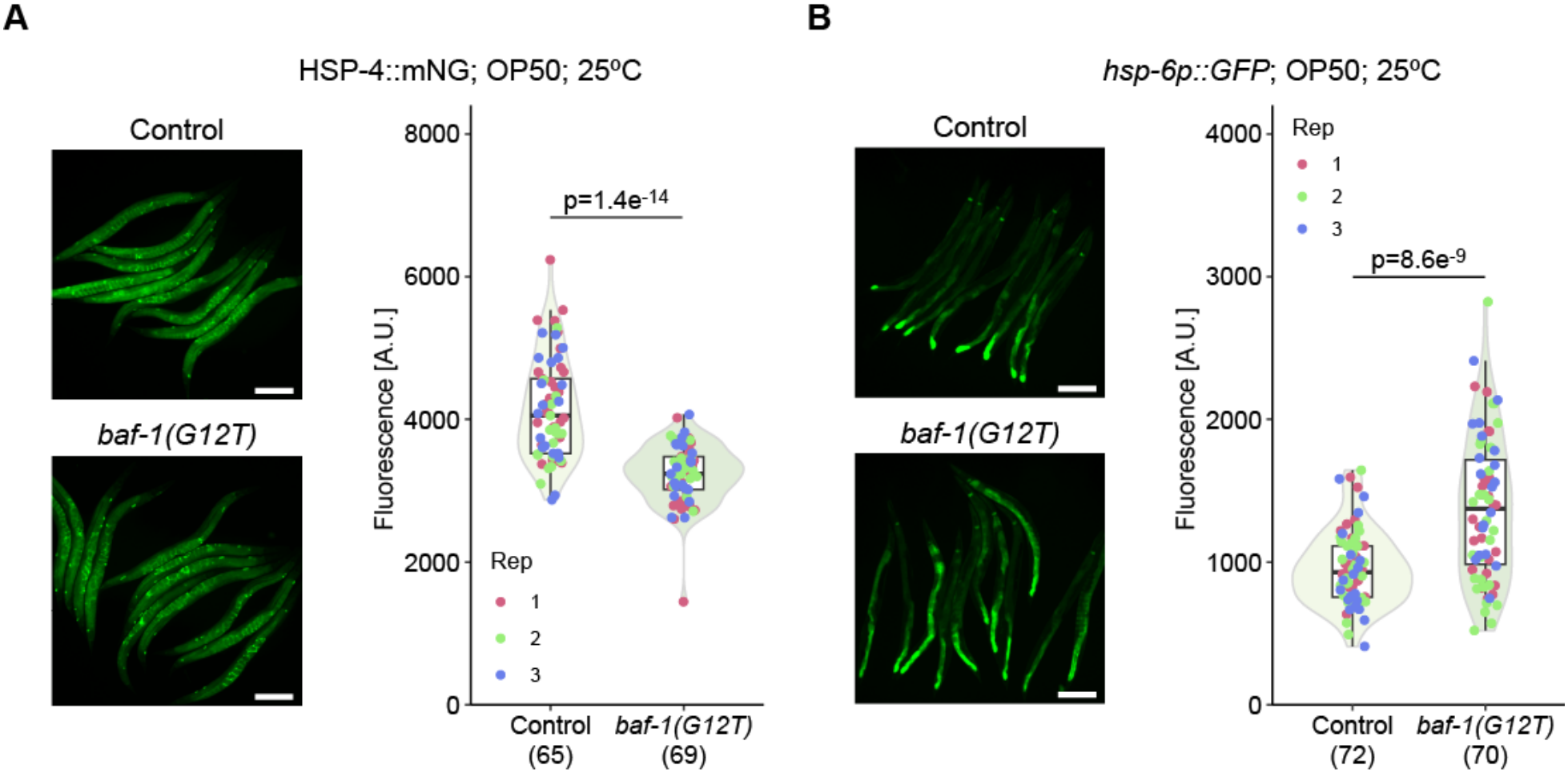
Unfolded protein response genes are deregulated in *baf-1(G12T)* mutants. (**A**-**B**) Fluorescence intensity of HSP-4::mNG fusion protein (**A**) or GFP expressed from the *hsp-6* promoter (**B**) on day 1 of adulthood. Hermaphrodites were raised at 25°C on *E. coli* OP50. Each dot represents an individual, which is color-coded according to independent biological replicates. The median is shown as a thick line; box limits are the 25th and 75th percentiles; whiskers denote 1.5 times the interquartile range. The numbers of observed animals are indicated in brackets. P-values from two-sided t-tests. Representative micrographs are shown next to the graphs. Scale bars 200 µm.

### BAF-1(G12T) affects chromatin accessibility and gene expression

To identify genes and pathways responsible for the changes that lead to neuroprotection, we used DamID to probe chromatin accessibility and gene expression in neurons (*25*). We used the FLP-FRT system to express tissue-specifically low levels of DNA adenine methyltransferase (Dam) from *E. coli* fused to either RNA polymerase subunit RPB-6 or GFP. Dam::RPB-6 methylates adenines in GATC sequences in active genes during transcription, whereas the methylation of GATC sequences by GFP::Dam is a sensor for chromatin accessibility (*26–28*). Thus, the signal from GFP::Dam provides a direct readout of chromatin compactness and serves also as normalization for Dam::RPB-6 in RNA polymerase DamID (RAPID).

The GATC methylation patterns correlated between biological replicas for each transgene and genotype (fig. S3A-B). We first focused on chromatin accessibility at the level of individual GATC fragments of which there are ~269,000 in the *C. elegans* nuclear genome with a median size of 210 bp. 81838 fragments were detected with ≥2 reads in each of the six GFP::Dam samples, and of these, 717 fragments (0.88%) had significantly different accessibility in *baf-1(G12T)* (Fold Change = 2; FDR = 0.05). We noted that a similar analysis in the intestine and hypodermis of *C. elegans* found no differences in *baf-1(G12T)* hermaphrodites (*9*), suggesting that the effect may be specific to neurons. The 717 fragments were intersected with gene coordinates from WormMine, including 1 kb promoter sequences. 634 genes were more open in the mutant, whereas only 39 genes were less accessible (Fig. 3A-B; data S1). Changes were observed both in promoters and inside gene bodies (e.g. *ptl-1*/MAP-4 and *klc-2*/KLC1-2, respectively; Fig. 3A). We repeated the analysis after binning the reads in consecutive 2 kb fragments and found again more genes with increased rather than decreased accessibility (453 and 33 genes, respectively; data S1). Interestingly, among the genes with increased accessibility in *baf-1(G12T)* hermaphrodites were several related with endocytosis and vesicular transport (e.g. *chc-1*/CLTC-L1, *dhc-1*/DYNC1H1, *klc-2*/KLC1-2, *vps-33*.*2*/VPS33B, and *vps-60*/CHMP5), unfolded protein response (e.g. *crld-1*/CRELD2, *hrdl-1*/AMFR, and *tmed-1*/TMED1-5), and ribosome biogenesis and protein synthesis (e.g. *eef-1A*.*1*/EEF1A1-2, C34E10.10/UTP23, and ZK792.5/NOP9) (Fig. 3B; data S1)). Systematic evaluation of genes harboring GATC fragments with altered accessibility identified multiple enriched tissue and phenotype terms (*29*)(data S2). The majority of the Phenotype Enrichment Analysis terms were related to the nervous system, such as chemosensory behavior and transmission of nerve impulse, indicating that the *baf-1(G12T)* mutation affects mainly genes active in neurons (Fig 3C; data S2). Of relevance to the neuroprotection described in this study, protein degradation also appeared as a significantly enriched phenotype term, based on increased accessibility of 14 genes, including *kcnl-1*/KCNN4, *let-60*/HRAS, and *mpk-1*/MAPK1.

**Fig 3.**
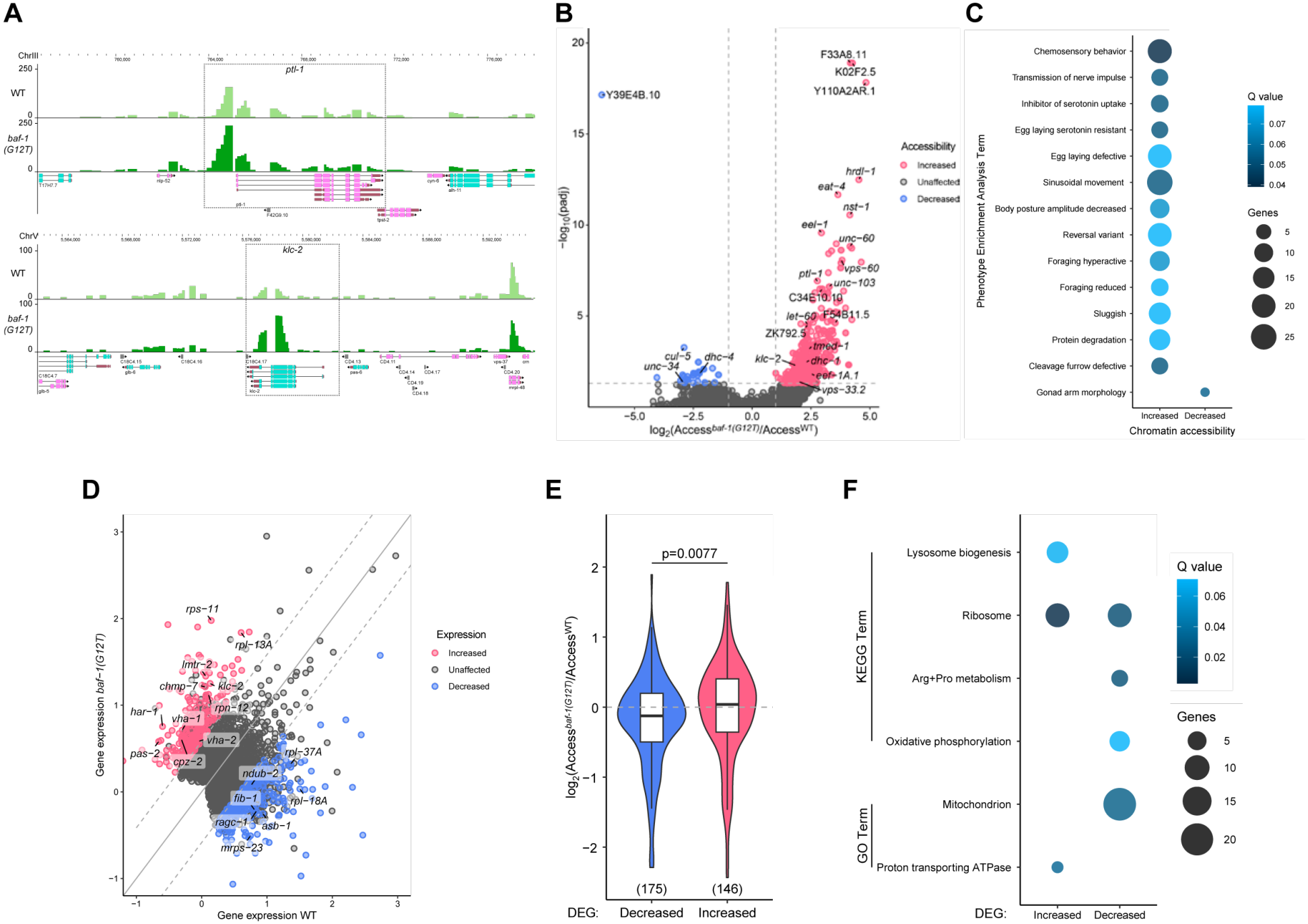
The *baf-1(G12T)* mutation induces chromatin opening and deregulates gene expression in neurons. (**A**) Genome browser views of *ptl-1* (top) and *klc-2* (bottom) loci. Normalized GFP::Dam reads in neurons from either control (light green) or *baf-1(G12T)* mutant (dark green) hermaphrodites as proxies for chromatin accessibility. Chromosome coordinates and gene structures are depicted above and below the read tracks, respectively. (**B**-**C**) Global analysis of chromatin accessibility. Genes with significantly increased and decreased accessibility in neurons of *baf-1(G12T)* mutants are represented by red and blue dots, respectively (**B**). Several phenotype enrichment analysis categories were significantly enriched among the genes with altered accessibility (**C**). (**D**) Scatter plot representing gene expression levels in control (x-axis) and *baf-1(G12T)* mutant (y-axis) hermaphrodites. Genes with increased and decreased expression in neurons of *baf-1(G12T)* mutants are represented by red and blue dots, respectively. (**E**) Change in chromatin accessibility in neurons of *baf-1(G12T)* mutants compared to control hermaphrodites plotted for genes identified by RAPID to be deregulated in neurons of *baf-1(G12T)* mutants. The numbers in brackets indicate the number of genes in each category. Genes with ≤5 reads in any of the six GFP::Dam samples were discarded from the analysis. P-value from Wilcoxon rank-sum tests with continuity correction. (**F**) Gene ontology and pathway analyses identified enriched terms among differentially expressed genes (DEG) with either increased or decreased expression. The color and size of the symbols in (**C**) and (**F**) reflect the Q-values and the number of genes in each category, respectively.

Next, we analyzed alterations in gene expression in neurons by calculating changes in the Dam::RPB-6/GFP::Dam signal ratio between control and *baf-1(G12T)* hermaphrodites. Using a fold change of 1.5 in the log2 scores as threshold (see Materials and Methods), we detected 254 genes with increased expression in *baf-1(G12T)* mutants and 275 genes with decreased expression (Fig. 3D; data S3). Strikingly, among the genes with increased transcription, many belong to the same functional categories as the genes with increased chromatin accessibility. These include genes related to endosomes, lysosomes, and vesicular transport (e.g. *chmp-7*/CHMP7, *cln-3*.*3*/CLN3, *klc-2*/KLC1-2, *lmtr-2*/LAMTOR2, *vha-1*/ATP6V0C, and *vha-2*/ATP6V0C), unfolded protein response (e.g. *icd-2*/NACA4P and Y38F1A.2/RNF170), and ribosome biogenesis and protein synthesis (e.g. *eef-1A*.*1*/EEF1A1-2, *rpl-10a*/RPL10A, *rpl-13A*/RPL13A, and *rps-11*/RPS11). Other ribosome- and translation-related genes were among the downregulated genes (e.g. *eif-3*.*D*/EIF3D, *fib-1*/FBL, *rpl-9*/RPL9, and *rpl-18A*/RPL18A), suggesting a complex deregulation of protein synthesis (*30*). Comparing the changes in chromatin accessibility among the genes that had either decreased or increased expression in *baf-1(G12T)* mutants revealed a subtle but significant positive correlation between increased transcription and more accessible chromatin (Fig. 3E). However, the reverse was not observed: evaluating transcription across 129 expressed genes with increased accessibility in *baf-1(G12T)* mutants did not reveal a general change in expression (fig. S3C). This is in accordance with the general notion that open chromatin generally provides a permissive environment for transcription, but accessibility alone is insufficient to establish productive gene expression (*31*). To comprehensively identify functional gene classes among the deregulated genes in neurons, we used g:Profiler, which integrates numerous databases, including Gene Ontology and Kyoto Encyclopedia of Genes and Genomes (KEGG) (*32*). In addition to the classes already mentioned, this revealed oxidative phosphorylation and mitochondrion as enriched terms among the genes with decreased expression (Fig. 3F; data S4). This suggests that energy production may be reduced in neurons of *baf-1(G12T)* mutants and could explain the increase in expression of the UPR^mt^ reporter *hsp-6p::GFP* (Fig. 2B-C).

### Altered endolysosomal trafficking in *baf-1(G12T)*

Based on the observed changes in chromatin accessibility and gene expression, we speculated that the reduction of polyQ aggregate numbers as well as the alleviation of behavioral and mobility defects by the *baf-1(G12T)* allele could be due to an alteration in endolysosomal trafficking in neurons. Several studies support the notion that endolysosomal flux is perturbed by aggregation-prone proteins (*33, 34*). In agreement with this idea, we observed previously that inhibition of LIS1, a dynein motor regulator, or VPS16, a subunit of endosomal regulators HOPS and CORVET, rescues nuclear defects and embryonic lethality in NGPS-derived fibroblasts and sensitized *baf-1(G12T); gfp::lmn-1* worms, respectively (*30*). Using RNA interference (RNAi), we interrogated additional genes related to the endolysosomal machinery, including dynein and kinesin motors and their regulators (*35*), HOPS and CORVET components, as well as RAB genes that regulate lysosomal function and endosomal maturation (*36*), and members of the linker of nucleoskeleton and cytoskeleton (LINC) complexes (*37*) (fig. S4). We note that this assay is limited by the fact that targeting essential genes can only reduce embryonic lethality in sensitized *baf-1(G12T); gfp::lmn-1* worms within a certain range of incomplete knockdown efficiency. Thus, the number of retrieved genes most likely underrepresents the implication of pathways interacting genetically with the NGPS mutation. Depletion of either dynein light chain 1 (DLC-1/DYNLL1-2), vacuolar protein sorting factor 11 (VPS-11/VPS11), RAB family 7 (RAB-7/RAB7A), or LINC complex members zygote-defective embryonic lethal 12 (ZYG-12/HOOK1; mem), and SUN domain protein 1 (SUN-1/SUN5) significantly restored embryonic and larval viability in *baf-1(G12T); gfp::lmn-1* animals (Fig. 4A; fig. S4). This indicates that retrograde endosomal transport, specifically the fusion of late endosomes with lysosomes, as well as the communication between endosomes and the nucleus is altered *in baf-1(G12T)* mutants.

**Fig 4.**
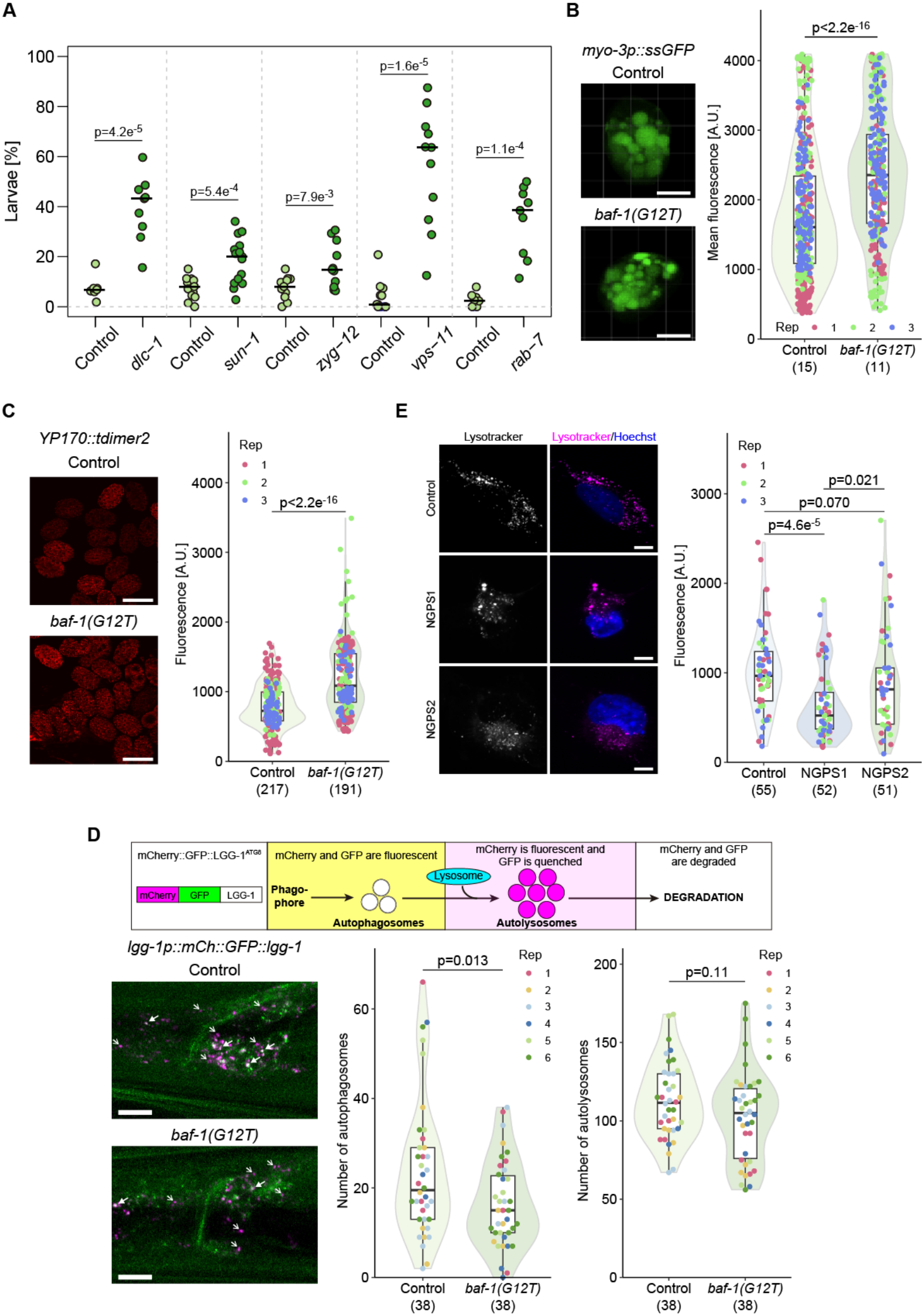
The NGPS mutation affects vesicular trafficking. (**A**) Percentage of viable offspring of *gfp::lmn-1; baf-1(G12T)* hermaphrodites fed with either control RNAi bacteria (light green) or RNAi bacteria targeting LINC and vesicular transport factors (dark green). Each dot corresponds to an independent RNAi plate inoculated with three adult hermaphrodites. Horizontal lines reflect the medians. (**B**) Fluorescence intensity of GFP endocytosed by coelomocytes. Each dot in the graph represents an individual vesicle. The micrographs show 3D reconstructions of representative coelomocytes. Scale bars 5 µm. (**C**) Fluorescence intensity of YP170::tdimer2 in young embryos. Each dot in the graph represents an individual embryo. The micrographs show single confocal planes. Scale bars 50 µm. (**D**) Visualization of autophagosomes and autolysosomes in neurons of control and *baf-1(G12T)* hermaphrodites at day 1 of adulthood. mCherry and GFP signals of the dual reporter mCherry::GFP::LGG-1 are displayed in magenta and green, respectively, in micrographs. Closed and open arrows indicate autophagosomes (white signal) and autolysosomes (magenta signal only), respectively. Scale bars 10 µm. Quantification of autophagosomes and autolysosomes (left and right graphs, respectively). Each dot corresponds to an individual animal. (**E**) Micrographs of fibroblasts from a healthy donor (Control) and two NGPS patients stained with lysotracker (grey scale in left images; magenta in right images) and Hoechst (blue in right images). Scale bar 10 µm. Graph depicts fluorescence intensity of lysotracker with each dot representing an individual cell. Color coding of dots in **B**-**E** reflects independent biological replicates. The median is shown as a thick line; box limits are 25th and 75th percentiles; whiskers denote 1.5 times the interquartile range. The numbers of observed animals (**B, D**), embryos (**C**) and fibroblasts (**E**) are indicated in brackets. P-values from two-sided t-tests (**A, D**) and Wilcoxon rank sum tests with continuity correction (**B**-**C, E**).

Next, we studied endolysosomal flux at the cellular level. First, we measured the uptake of soluble GFP released by muscle cells and endocytosed by coelomocytes (*38*). Our results showed that GFP-containing vesicles within coelomocytes were on average 31% brighter in *baf-1(G12T)* worms than in controls (Fig. 4B). Analysis of GFP mRNA levels by quantitative reverse transcription PCR ruled out that the brighter GFP intensity was due to an increase in transcription in muscle cells (fig. S5A). We also checked endocytic perturbations by quantifying the amount of yolk protein 170 (YP170; aka VIT-2) fused to the fluorescent protein tdimer2 in embryos (*39*). YP170 is expressed in the intestine of adult hermaphrodites, secreted into the body cavity, and endocytosed by oocytes to serve as energy storage in developing embryos. Similar to coelomocytes, the average intensity of the YP170 reporter was 51% higher in *baf-1(G12T)* embryos compared to control embryos (Fig. 4C). The observations in coelomocytes and embryos clearly indicated alterations in endolysosomal trafficking, possibly due to increased endocytosis and/or reduced degradation of endocytosed molecules.

To analyze intracellular trafficking, we generated a dual-color-tagged LGG-1/Atg8 reporter designed to label and discriminate between autophagosomes (AP) and autolysosomes (AL). The reporter is based on a tandem mCherry::GFP cassette fused to LGG-1 (*40*), situated downstream of a Frt-flanked stop cassette to enable tissue-specific expression (*41*). When combined with a panneuronal FLP driver, expression of mCherry::GFP::LGG-1 was detected throughout the nervous system. Puncta with both mCherry and GFP signals corresponded to AP, whereas the GFP signal was quenched in AL because of their lower pH, and only the mCherry signal was detectable. We observed on average 23.8 AP in control animals and 16.3 AP in *baf-1(G12T)* mutants, corresponding to 32% decrease (Fig. 4D, left graph). A trend for fewer AL was also detected (9%; 113 AL in control versus 103 in *baf-1(G12T))* (Fig. 4D, right). We also quantified AP and AL in pharyngeal cells and found a significant decrease from a median of 7 AP in control animals to a median of 3 AP per *baf-1(G12T)* mutant (fig. S5B-C, left). In contrast, the median number of AL was approximately 90 in both control and *baf-1(G12T)* animals (fig. S5B-C, left). A possible interpretation is that the NGPS mutation stimulates the fusion of AP with lysosomes. A similar observation was made in intestinal cells, although the trend for fewer AP was not statistically significant in this tissue (fig. S5C, right).

Finally, based on the reduced number of autophagosomes and autolysosomes in neurons of *baf-1(G12T)* nematodes, we investigated lysosome abundance in immortalized fibroblasts from two human NGPS patients (*30*). Compared to a control cell line from an age-matched healthy person, median lysotracker intensity was reduced by 46% and 16% in NGPS1 and NGPS2 cells, respectively (Fig. 4E). The difference in lysotracker signal between NGPS1 and NGPS2 cells is concordant with previous studies that have reported differences in various parameters, including nuclear size, with NGPS1 and NGPS2 having smaller and larger nuclei, respectively, compared to the control cell line (Fig S6). The reduced lysotracker signal indicates that the progeria mutation affects lysosomes in NGPS fibroblasts. However, additional experiments are required to determine whether NGPS cells contain fewer lysosomes or if these are less acidic.

## Discussion

Aging is an extremely complex process featuring alterations at the molecular, cellular, tissue, and interorgan communication levels (*1, 2, 42*). Such changes make organisms prone to neurodegenerative disorders in old age. Progerias are accelerated aging disorders that offer a unique framework to study the aging process, as patients experience many symptoms of natural aging. However, they do not develop neurodegeneration. Here, we showed that a progeria mutation protects against models of Huntington’s disease and Joseph-Machado ataxia. Current theories indicate that these aggregates interfere with the correct physiology of neurons, leading to neurodegeneration. Our experiments clearly showed that the number of polyQ aggregates in neurons was reduced by approximately 50% in *baf-1(G12T)* mutants. Interestingly, for other tissues analyzed, the presence of *baf-1(G12T)* did not decrease the abundance of polyQ aggregates. These results indicate a neurospecific protective mechanism. We are aware that some studies support the hypothesis that soluble monomers, rather than accumulation of aggregates, is the direct cause of neurodegeneration(2). As the goal of this study was not to discriminate between these explanations, we also performed behavioral studies to analyze whether the NGPS mutation prevented functional decline of the nervous system. Importantly, the *baf-1(G12T)* mutation partially rescued behavioral problems in models of both Huntington’s disease and Machado–Joseph ataxia. These results pave the way to explore whether BAF-associated progeria also protects against other neurodegenerative diseases, such as Alzheimer’s disease, Parkinson’s disease, and amyotrophic lateral sclerosis, and whether similar mechanisms may exist in Hutchinson-Gilford progeria syndrome and late-onset progerias, such as Werner syndrome. It has been proposed that expression of miRNA9 in neural cells is responsible for maintaining low levels of lamin A and progerin compared to other cell types, thereby protecting neurons in HGPS patients against accelerated aging (*43*). However, later experiments showed that ectopic expression of progerin in neurons did not lead to alterations in either neurological functions or behavior (*44*).

There is a growing body of studies favoring the connection between neurodegeneration and alterations in endolysosomal trafficking, highlighting that α-synuclein, β-amyloid, C9orf72, and polyQ aggregates impair the endolysosomal machinery (*33, 45*). Interestingly, multiple genes related to endocytosis, vesicular transport, and unfolded protein response were found to be more accessible and/or deregulated in the nervous system of *baf-1(G12T)* nematodes. Moreover, we identified a strong genetic interaction between the *baf-1(G12T)* allele and several genes involved in organelle and vesicular trafficking, suggesting that endosome and lysosome function is altered in progeria. We previously reported that depletion of LIS1 and VPS16 in NGPS-derived fibroblasts and *baf-1(G12T)* nematodes ameliorated multiple phenotypes (*30*). In this study, we identified additional endolysosomal-related genes that rescued embryonic lethality in sensitized NGPS nematodes upon silencing: *dlc-1, sun-1, zyg-12, vps-11*, and *rab-7*. SUN-1 and ZYG-12 act together to form the LINC complex, which connects the cytoskeleton to the nuclear lamina(*37*). However, ZYG-12 has also been proposed to act on endosomes (*46*). In accordance with our observations, SUN1 inhibition is beneficial in fibroblasts from HGPS patients by preventing cellular senescence(*47*). The fact that inhibition of dynein and related components, but not inhibition of kinesin and its regulators, improved the viability of *gfp::lmn-1; baf-1(G12T)* nematodes indicates that retrograde, and not anterograde, transport is altered in NGPS. Furthermore, the observation that silencing *rab-7* and not *rab-5* rescued embryonic lethality suggests that the alteration in retrograde transport may involve a step in which late endosomes fuse with lysosomes. Finally, we note that the human orthologs of many of the deregulated genes in the neurons of *baf-1(G12T)* mutants, as well as most of the positive candidates in our RNAi screen, have been linked to neurological diseases, including KLC2 (spastic paraplegia, optic atrophy, and neuropathy [SPOAN])(*48*), LIS1 (lissencephaly)(*49*), VPS11 and VPS16 (early onset dystonia and leukodystrophy)(*50*), and RAB7 (Charcot-Marie-Tooth disease)(*51*), ATP6V0C (early onset epilepsy)(*52*), and CLN3 (neuronal ceroid lipofuscinoses)(*53*).

In agreement with our transcriptomic data, two fluorescent reporters of endocytosis in coelomocytes and embryos were brighter in *baf-1(G12T)* mutants, whereas the results with an autophagy reporter suggested increased flux from phagophores through autophagosomes to autolysosomes and protein degradation. Moreover, mitochondrial UPR was stimulated in *baf-1(G12T)* nematodes in the absence of external stress. We interpret these data as a strong indication that clearance of proteins destined for degradation, including aggregation-prone proteins, is enhanced in *baf-1(G12T)* mutants. Analysis of human NGPS fibroblasts also revealed changes in lysosomes, which would be relevant to explore in other cell types as well, in particular in neurons.

In conclusion, our study discovered an unexpected protective role of a progeria-causing mutation in BAF against polyQ-induced neurological defects. Protection involves changes in the accessibility and expression of genes responsible for vesicular transport and proteostasis. Future experiments should explore ways to uncouple the beneficial effects of the BAF mutation in neurons from the deleterious accelerated aging symptoms in other cell types.

## Acknowledgments

We are grateful to Juan Manuel Moreno Casasola, Bárbara Sánchez Ruiz, Marina Hernández Ballester, Ángeles Bretón Robles, and Nina Mellmann for assistance in molecular cloning, genetic crosses and cell culture, Ana Fernández-Miñán from the CABD Functional Genomics Facility, Katherina García from the CABD Imaging Facility and Ildefonso Cases from the CABD Bioinformatics Facility for technical assistance, Vladimir Benes from EMBL GeneCore for advice on sequencing of DamID libraries, Anne Janssen, Delphine Larrieu and Carlos López-Otin for sharing human cell lines, Richard I. Morimoto for sharing *C. elegans* strains and Delphine Larrieu for insightful comments on the manuscript. We also acknowledge the Caenorhabditis Genetics Center (CGC), which is funded by the National Institutes of Health (NIH) Office of Research Infrastructure Programs (P40 OD010440), and WormBase. Andrea del Valle Carranza was supported by the MODFAT-HD (PCI2021-122099-2B) grant, funded by MCIN/AEI/doi:10.13039/501100011033 and by a postdoctoral Marie Skolodowska-Curie fellowship funded by the European Union through the “NextGenerationEU/PRTR” and Agencia Estatal de Investigación. Patricia de la Cruz Ruiz was supported by a postdoctoral contract from the Juan de la Cierva Program, Ministerio de Ciencia, Innovación y Universidades, Spain (JDC2023-051269-I). Anita G. Fernandez was supported by the Fulbright U.S. Scholar Program.

## Funding

Ministerio de Ciencia, Innovación y Universidades (MCIU), Agencia Estatal de Investigación, with support from the European Regional Development Fund grant CEX2020-001088-M; doi:10.13039/501100011033 (PA)

Ministerio de Ciencia, Innovación y Universidades (MCIU), Agencia Estatal de Investigación, with support from the European Regional Development Fund grant PID2022-137162NB-I00; doi:10.13039/501100011033 (PA)

Ministerio de Ciencia, Innovación y Universidades (MCIU), Agencia Estatal de Investigación, with support from the European Regional Development Fund grant PID2025-169707NB-I00; doi:10.13039/501100011033 (PA)

Ministerio de Ciencia, Innovación y Universidades (MCIU), Agencia Estatal de Investigación, with support from the European Regional Development Fund grant PID2024-155904NB-I00; doi:10.13039/501100011033) (AMV)

Instituto de Salud Carlos III (ISCIII) grant PI23/00455 (RPVM) Instituto de Salud Carlos III (ISCIII) grant PI26/00130 (RPVM)

Consejería de Universidad, Investigación e Innovación; program to support the “Unidad de Excelencia María de Maeztu Centro Andaluz de Biología del Desarrollo” (PA)

## Author contributions

Conceptualization: AFL, PA Methodology: AFL, AVC, AGF, CA

Investigation: AFL, AVC, AGF, MLJ, JFA, MK, CM, BW, PCR, MAOT, PA

Visualization: AFL, AVC, MLJ, CM, PCR, PA Funding acquisition: AMV, RPVM, PA Project administration: AFL, PA

Supervision: AFL, AMV, MAOT, RPVM, PA Writing – original draft: AFL, PA

Writing – review & editing: AFL, AVC, AGF, PA

## Competing interests

Authors declare that they have no competing interests.

## Data, code, and materials availability

The DamID datasets produced in this study are available in the NCBI Gene Expression Omnibus database as GSE353760.

## Supplementary Materials

Materials and Methods Figs. S1 to S4

Tables S1 to S3

References(*11–13, 15, 24, 38, 39, 41, 54–65*)

Data S1 to S4

## Notes

### Competing Interest Statement

The authors have declared no competing interest.

