## Supplementary material for "A progeria mutation in BAF protects neurons against polyQ aggregation": Material and Methods; Fig. S1-S6

Corresponding author: afralun@upo.es, pask@upo.es


**The PDF file includes:**

Materials and Methods
Figs. S1 to S6
Tables S1 to S3
References

**Other Supplementary Materials for this manuscript include the following:**

Data S1 to S4

### Materials and Methods

#### Strains and maintenance

The *C. elegans* strains used in this study are listed in table S1 and were cultured at 16°C or 20°C, unless specified, as described (*54*). The combination of the *baf-1(G12T)* mutation with different reporters was performed in two steps. First, the reporters were crossed with the endogenously tagged *mCherry::baf-1* allele. Second, these intermediate strains were crossed with *baf-1(G12T)* and F2 progeny without expression of mCherry::BAF-1 were selected. Finally, the presence of the *baf-1(G12T)* mutation was confirmed by PCR using primers B357 and B495 (see table S2) and digestion with the *Hpy99*I restriction enzyme, whose recognition sequence is only present in *baf-1(G12T)*.

#### Molecular cloning and *C. elegans* transgenesis

Plasmid pBN577 *eft-3p::FRT::mC::mut_his-58::FRT::mCherry::GFP::lgg-1* for FLP-induced tissue-specific expression of dual color-tagged LGG-1 reporter was generated by a combination of conventional cloning and Gibson assembly, using plasmid pBN209 *hsp16.41p::FRT::mCherry::his-58::FRT::dam::emr-1* (*55*) as backbone. First, the FRT-flanked *mCherry::his-58* cassette in pBN209 was mutated to render it non-fluorescent. The *eft-3* promoter and the *lgg-1* coding sequence were amplified from genomic DNA with primers B1362+B1363 and B1672+B1673, respectively. Primers B1668+B1669 and B1670+B1671 were used to amplify mCherry and GFP, respectively, from pBN154 (*41*). The integrity of the construct was verified by whole-plasmid sequencing, and the transgene was inserted into the *ttTi5605* locus in chromosome II of strain EG6699 by MosSCI (*41*). Expression of mCherry::GFP::LGG-1 in neurons was achieved by crossing to BN507 *rgef-1p::FLP* (table S1).

#### Imaging and quantification of polyQ-based aggregates

Neuronal polyQ aggregates were quantified using *C. elegans* models expressing either 40 glutamines fused to YFP (Q40::YFP) or ataxin-3 containing a Q130 expansion and fused to YFP (AT3Q130::YFP) under the control of the *rgef-1* promoter (*11*, *12*). Because tracking neuronal aggregation of Q40::YFP across the whole animal is technically challenging, we restricted our analysis to the ventral nerve cord. AM101 *rgef-1p::Q40::YFP* and BN1529 *rgef-1p::Q40::YFP; baf-1(G12T)* animals were grown at 25°C from the embryonic stage, and each genotype was scored in at least 30 1-day-old adults. Experiments were performed three independent replicates. Aggregates were counted using a Leica DM2500 LED microscope equipped with a THUNDER Imaging System.

The number of *AT3Q130::YFP* aggregates was quantified in the control strain AM685 *rgef-1p::AT3Q130::YFP* and in the mutant strain BN1563 *baf-1(G12T); rgef-1p::AT3Q130::YFP*. Eggs were incubated at 25°C, and after 3 days, animals were mounted on microscope slides in 50 mM sodium azide and imaged using a Leica DM2500 LED microscope equipped with a THUNDER Imaging System and a 63x objective. Quantification was restricted to the head region between the mouth and the posterior pharyngeal bulb. Image acquisition settings were kept constant across all samples. Z-stacks were acquired to cover the entire thickness of the animal, and maximum intensity Z-projections were generated. Fluorescent puncta were counted using the Find Maxima function in ImageJ, with a prominence threshold set based on control animals. At least 10 animals were analyzed per replicate across three independent biological replicates. To prepare figures, brightness and contrast were adjusted for better visualization, and images were cropped or rotated; no other image manipulations were performed.

In the muscle polyQ model, expression of the Q40::YFP transgene under the *unc-54* promoter results in inclusion body formation in body wall muscle cells (*13*). AM141 *unc-54p::Q40::YFP* and BN1596 *unc-54p::Q40::YFP; baf-1(G12T)* worms were grown at 25°C from the embryonic stage until adulthood. The number of Q40::YFP inclusion bodies in muscle cells was counted *in vivo* in each animal using a Leica M165 fluorescence stereoscope. Scoring was based on at least three independent experiments, in which we counted at least 10 animals per genotype.

To monitor intestinal Q44::YFP aggregates, OG412 *vha-6p::Q44::YFP* (*14*) and BN1609 *vha-6p::Q44::YFP;baf-1(G12T)* were grown at 25 °C from the embryonic stage. After 48 h, the worms reached adulthood, and incubation was continued for an additional 5 days. Worms were anesthetized in a drop of 10 mM levamisole on top of a flat 1% agarose pad, covered with a coverslip, and imaged using a Nikon A1R confocal microscope equipped with a 10x objective. Q44::YFP aggregates were quantified using Fiji by segmenting individual worms and adjusting the thresholds to create a binary mask, where aggregates were automatically counted.

#### Behavioral assay with nematodes expressing AT3Q130::YFP

Exploratory behavior was assayed as described (*11*). Approximately 50 hermaphrodites per strain (N2, BN808 *baf-1(G12T)*, AM685 *rgef-1p::AT3Q130::YFP*, and BN1563 *baf-1(G12T)*; *rgef-1p::AT3Q130::YFP*) were grown from embryos and throughout larval development and adulthood at 25°C. At 48 h, the hermaphrodites had reached adulthood (=day 1), and we analyzed adults on days 1, 2, and 4. Five worms were placed on an NGM plate without food with a 1 cm-diameter circle drawn on the base of the plate. After 2 min, the number of worms that moved out of the circle was counted. This was repeated until 30 worms per strain and replica were analyzed.

We also assessed the motility capacity of young adults through the thrashing assay (*56*) in AM685 and BN1563 hermaphrodites kept at 25°C from the egg stage until the time of the experiment. This method involves counting the number of thrashes exhibited by the animals while swimming in M9 buffer. A thrash was considered to be when the animal moved its head and tail simultaneously. Prior to scoring the thrashes, the nematode was allowed to acclimate for 30 s, and then the number of thrashes was recorded for the subsequent 30 s. Each animal was individually collected in a well for analysis. To calculate mean values, the average number of thrashes was extrapolated to 1 min. We analysed at least 30 worms for each genotype in three independent experiments, all carried out at 20°C. Any animal damaged during handling was excluded from the analysis.

Chemotaxis assays were performed as described (*57*). AM685 and BN1563 strains were grown at 25°C from embryos through larval development and into adulthood. At least 20 synchronized animals were collected and placed at the centre of an NGM plate with a uniform lawn of *E. coli OP50* covering the entire surface. The plate was divided into four quadrants: two opposite quadrants received the attractant (1 µL of 0.1% benzaldehyde in 100% ethanol; Sigma) together with 1 µL of 0.05 M sodium azide, and the other two received the control (1 µL of 100% ethanol) together with 1 µL of 0.05 M sodium azide. The chemotaxis index (CI) was determined as the average percentage of worms in the attractant quadrants at 15 min and 30 min. For each replicate, the ratio of the CI of BN1563 *baf-1(G12T)* versus the CI of AM685 control animals was calculated.

#### Nose-touch assay

Nose touch response was examined using an eyelash-mediated mechanosensory assay (*58*). Worms of strains N2, BN808 *baf-1(G12T)*, HA659 *osm-10p::GFP + osm-10p::HTTQ150* (*15*), and BN1564 *baf-1(G12T)*; *osm-10p::GFP + osm-10p::HTTQ150* were placed on plates with a thin bacterial lawn and allowed to acclimate for 30 min. An eyelash mounted on a toothpick was positioned in front of a forward-moving worm, and reversal upon nose contact was scored as a positive response. Animals that continued moving forward or moved under, over, or alongside the eyelash without reversing were scored as non-responsive (*59*).

Each worm was tested five times with approximately 30 s between touches. Individual response rates were calculated from the five trials per worm, and biological replicate means were calculated from the average response rates of the worms tested in each replicate. At least 10 worms per strain were analyzed for each assay.

#### Imaging and quantification of *hsp-6p::GFP* and *hsp-4::mNG* expression

Strains GLW47 *hsp-4::mNG*, BN1407 *hsp-4::mNG; baf-1(G12T)*, SJ4100 *hsp-6p::GFP* (*24*), and BN1538 *baf-1(G12T); hsp-6p::GFP* were grown until the specified age and under specific temperature and food conditions for each experiment. Approximately 20 worms per condition and strain were anesthetised for 5 minutes in a 1.5 ml tube containing 7 µL of 10 mM levamisole. Then, worms were gently transferred with a pipette to a 2% agarose pad and covered with a coverslip. Whole-body fluorescent images of *hsp-6p::GFP* and HSP-4::mNG were acquired using a Leica M205 FCA stereoscope equipped with a 5x Plan Apo objective and a Hamamatsu Orca-Flash 4.0LT camera. The exposure time and zoom were 1 s and 7.4, respectively, for all images. Image analysis was performed using Fiji.

#### Quantification of soluble GFP uptake by coelomocytes

Embryos of the GS1912 *myo-3::ssGFP* (*38*) and BN1442 *myo-3::ssGFP; baf-1(G12T)* strains were incubated at 25°C for 48 h until they developed into young adults. Animals were anesthetized for 5 minutes in a 1.5 ml tube containing 7 µL of 10 mM levamisole. Then, worms were gently transferred with a pipette to a 2% agarose pad and covered with a coverslip. A pair of anterior-most coelomocytes was imaged using a Nikon A1R confocal microscope with a 60x Plan Apo VC DIC N2 1.4 oil-immersion objective. Z-stack images were analyzed using Imaris software.

#### Quantification of yolk reporter present within embryos

Larvae at the L4 stage of strain RT368 *YP170::tdimer2* (*39*) and BN1597 *baf-1(G12T)*; *YP170::tdimer2* were incubated at 25°C. Adult progenies were transferred to a 3 µL drop of M9 on a coverslip and dissected with hypodermic needles to extract embryos. A microscope slide with a flat 1% agarose pad was gently lowered on top of the coverslip. Images were captured using a Nikon A1R confocal microscope with a 60x Plan Apo VC DIC N2 1.4 oil-immersion objective. Single-plane images of the embryos were acquired. For image analysis, we used Fiji to segment the embryos and quantify the average intensity per embryo. We included only young embryos that had not passed the bean stage.

#### Endolysosomal trafficking fluxes

Embryos of BN1625 *eft-3p>mC_mut::his-58>mCherry::GFP::lgg-1; rgef-1p::FLP* and BN1637 *eft-3p>mCherry_mut::his-58>mCherry::GFP::lgg-1; baf-1(G12T); rgef-1p::FLP* were grown at 25°C until they became 1-day old adults. Worms were immobilized in 10 mM levamisole and placed on 2% agarose pads. Z-stack images (1 µm steps) of the head were acquired using Nikon A1R confocal microscope with a 60x Plan Apo VC DIC N2 1.4 oil-immersion objective. Image analysis was done in Fiji by defining a ROI in the DIC channel to include both pharyngeal bulbs. Fiji’s colocalization threshold tool was used to create a new z-stack where colocalized mCherry (red) and GFP (green) puncta appeared in the blue channel. The ROI was applied to the maximum projection of the blue channel and the number of autophagosomes was determined using find maxima tool and adjusting the prominence to 100. Next, the ROI was applied to a maximum projection of the original mCherry channel and applying find maxima after prominence was set at 1000. Finally, we subtracted the number of autophagosomes to quantify the number of autolysosomes (mCherry-only puncta).

For intestinal and pharyngeal cells, images of day 1 adult animals from MAH215 *lgg-1p::mCherry::GFP::lgg-1* (*40*) and BN1556 *baf-1(G12T); lgg-1p::mCherry::GFP::lgg-1* strains were acquired and analyzed as above except that yellow puncta corresponding to autophagosomes were identified using the color threshold tool in Fiji.

#### Quantitative PCR

1000 synchronized embryos per strain and replica were grown at 25°C until they reached day 1 of adulthood. Worms were collected in M9-0.01% Tween and stored at -80°C in 500 uL of NZYol (NZYtech #MB18502) upon a snap freezing in liquid nitrogen. Five rounds of incubation for 2 min at 37°C and 20 s in liquid nitrogen were performed for disrupting the worms. 100 µL chloroform was added and centrifuged at 4°C to rescue RNA-containing aqueous phase. RNA was precipitated using 300 µL of isopropanol, 0.6 µL glycogen (20 mg/mL), and centrifuged at 4°C. Pellets were washed with 70% ethanol and resuspended in 20 µL DEPC-treated water. DNA molecules were eliminated by incubating samples with DNase I at 37°C for 20 min in a final volume of 50 µL. Reactions were stopped after adding 0.5 µL of 0.5 M EDTA. RNA was purified using the Monarch RNA Cleanup kit (NEB #T2030).

cDNA was obtained using the NZY First-Strand cDNA Synthesis kit (NZYTech #MB12501). Per sample, 600 ng of purified RNA were retrotranscribed and incubated for 10 min at 25°C, 30 min at 55°C, and 85°C for 10 min. Then, RNA was degraded by RNase H-treatment at 37°C for 20 min.

Relative levels of transcripts were measured by qPCR using a BIO-RAD CFX Connect Real-Time PCR Detection System. Reactions were prepared using NZYSupreme qPCR Green Master Mix (NZYTech) in a final volume of 10 µL per sample/well. The mRNA levels of *tba-1* were chosen as a housekeeping control (primers B1105 and B1106). Negative controls contained water. Absence of DNA contamination in RNA samples was analyzed by including a 1:20 RNA dilution per sample and replica, and *tba-1* primers. Transcriptional levels of ssGFP were determined using primers B1622 and B1623 and levels of YFP with primers B1690 and B1691. The PCR program started with 2 min at 95°C. Then, two steps, 5 s at 95°C and 30 s at 60°C, were repeated 40 cycles. Melting curves were obtained by incubation at 65°C for 5s and at 95°C for 50s.

#### RNA interference

RNAi-producing bacteria were obtained from the Ahringer library (*60*) and isolated on ampicillin (100 µg/mL) and tetracycline (50 µg/mL) plates. Bacteria were grown in 3 mL LB with ampicillin (100 µg/mL) at 37°C overnight. The next day, 100 uL of the grown cultures were seeded onto NGM plates supplemented with IPTG (240 µg/mL) and ampicillin (100 µg/mL). One day later, approximately 15 homozygous BN1336 *gfp::lmn-1; baf-1(G12T)* L4s were placed on each RNAi plate. The next day, worms were transferred to new RNAi plates: 3 worms per plate and 3 plates per RNAi clone and replica. Adult worms were removed after 7 hours of egg laying. The following day, we counted the number of unhatched eggs and larvae. All incubations were at 20°C.

#### DamID library preparation

RAPID technique was performed as previously described (*9*, *61*). Briefly, nematodes were grown for two generations feeding on *E. coli* GM119 (dam-). 4000 worms per strain were synchronized after bleaching treatment and grown at 20˚C on *E. coli* GM119 until L4 stage. Then, nematodes were collected in 30 µL aliquots and kept at -80˚C after a snap freezing in liquid nitrogen until processing. Worms were disrupted by performing 5 rounds of freezing in liquid nitrogen and thawing at 37˚C, and incubating them with proteinase K for 3 hours at 56˚C with mixing. Genomic DNA was purified using Qiagen DNeasy Blood and Tissue kit (Qiagen #69504) and precipitated with ethanol. Then, 200 ng of total DNA per strain and replica was digested with 10 units of *Dpn*I (NEB #R0176) for 6 hours at 37˚C and inactivated by heating at 80˚C for 20 min. Adaptors B914 ADRt and B915 ADRb were attached with T4 DNA ligase for 16 hours at 16˚C followed by inactivation of T4 DNA ligase by incubating for 10 min at 65˚C. DNA was purified with Agencourt AMPure XP® magnetic beads. Eluted samples were digested with 10 units of *Dpn*II (NEB #R0543) and purified again with magnetic beads. DNA was amplified by 19 cycles of PCR using primers B1436 AdRcc4N, B1437 AdRcc5N and B1438 AdRcc6N. PCR products were purified using QIAquick Purification kit. Libraries were prepared using NEBNext Ultra II DNA Library Prep Kit for Illumina (NEB #E7103), starting with 50 ng of DNA from the last step and 7 cycles of PCR. Finally, libraries were clean up with magnetic beads and sequenced on a Illumina NextSeq2000 platform at EMBL GeneCore. The libraries were sequenced twice to increase the number of reads; an additional purification step was performed at EMBL GeneCore between the two runs.

#### Bioinformatic analysis

FASTQ files from the two runs on the NextSeq2000 platform were merged and processed in R Studio using the pipelines RGeneDamIDSeq (https://github.com/damidseq/-RGeneDamIDSeq-) (*62*) for mapping of reads to GATC fragments, bins of fixed size (e.g., 2 kb), and genes. The pipeline includes a quality check where only reads that contain the DamID adapter (“CGCGGCCGAG”) and map to GATC sites in the *C. elegans* genome are retained for further analysis. The number of reads fulfilling these criteria ranged from 0.9 to 13 million (see table S3). UCSC genome version ce11 (BSgenome.Celegans.UCSC.ce11) was used for alignment.

For chromatin accessibility analysis, the DESeq2 package (*63*) was used to identify bins with significantly more or fewer reads with GFP::Dam in *baf-1(G12T)* hermaphrodites compared to control animals across the three replicates. A false discovery rate (FDR) of 0.05 was used as threshold. The analysis was restricted to GATC fragments and 2 kb bins containing ≥2 and ≥13 reads, respectively, in each of the six GFP::Dam samples. The ratio of GFP::Dam read in *baf-1(G12T)* versus control was calculated for each fragment or bin and $\log_2$-transformed. Finally, normalization was performed by subtracting the genome-wide average $\log_2$ ratio from the $\log_2$ ratio of each fragment or bin (*9*).

For RNA polymerase DamID, normalization of Dam::RPB-6 reads to GFP::Dam reads was performed using the damidseq_pipeline package (https://owenjm.github.io/damidseq_pipeline/) (*64*) on the bam files generated by the RDamIDSeq pipeline. Due to low read numbers in the Dam::RPB-6 *baf-1(G12T)* replica 1 sample, bam files of replicas 1 and 3 were merged and treated as a single replica (see table S3). Gene occupancy was computed as $\log_2$(Dam::RPB-6/GFP::Dam) with polii.gene.call (https://github.com/owenjm/polii.gene.call) using bedgraph output files from the damidseq_pipeline and WBCel235 gene annotation. A FDR of 0.05 was used as a threshold to call transcribed genes. Differentially expressed genes were identified as those genes with a difference in average polii ≥0.585 (equivalent to 1.5-fold change) and a difference in polii ≥0.3 for each replica.

Genome browser views were generated using the University of California Santa Cruz Genomics Institute Genome Browser (http://genome.ucsc.edu; (*65*)). The WormBase Enrichment Analysis Suite (http://www.wormbase.org/tools/enrichment/tea/tea.cgi;(*29*)) and (https://biit.cs.ut.ee/gprofiler/gost; (*32*)) were used for tissue enrichment, phenotype, gene ontology, and KEGG analyses.

#### Human cell culture and lysosome staining

Immortalized control (AG10803) and patient (NGPS5796 [NGPS 1] and NGPS5787 [NGPS 2]) fibroblast cell lines were kindly provided by Anne Janssen, Delphine Larrieu, and Carlos López-Otin (*5*, *30*). Cells were grown at 37°C in a 5% $CO_2$ incubator in Dulbecco’s modified Eagle’s medium (DMEM) containing 4.5 mg/mL glucose (Sigma #D5796) supplemented with 4 mM L-glutamine (Sigma #67513), 10% fetal bovine serum (Sigma #F7524), 100 units/mL penicillin, and 0.1 mg/mL streptomycin (Gibco #15140-122). Cells were free of mycoplasma, as assessed using BlasTaq PCR (Applied Biological Materials #G238), according to the manufacturer’s protocol. Staining of live cells was performed in DMEM without phenol red (Sigma #D1145) containing 50 nM LysoTracker Deep Red (Molecular Probes #L12492) and 1 µg/ml Hoechst 33342 for 30 min at 37°C in a 5% $CO_2$ incubator, followed by incubation in DMEM without phenol red for 30 min at 37°C in a 5% $CO_2$ incubator. Images were acquired using a Nikon A1R confocal microscope with a 40x Plan Fluor DIC H/N2 1.3 oil-immersion objective. Quantification of fluorescent signals was performed using FiJi on a sum projection of five focal planes.

#### Statistical analysis

Statistical analyses were performed in R Studio 2022.12.0 Build 353. Sample sizes, tests and corrections are indicated throughout the main text and in figure legends.

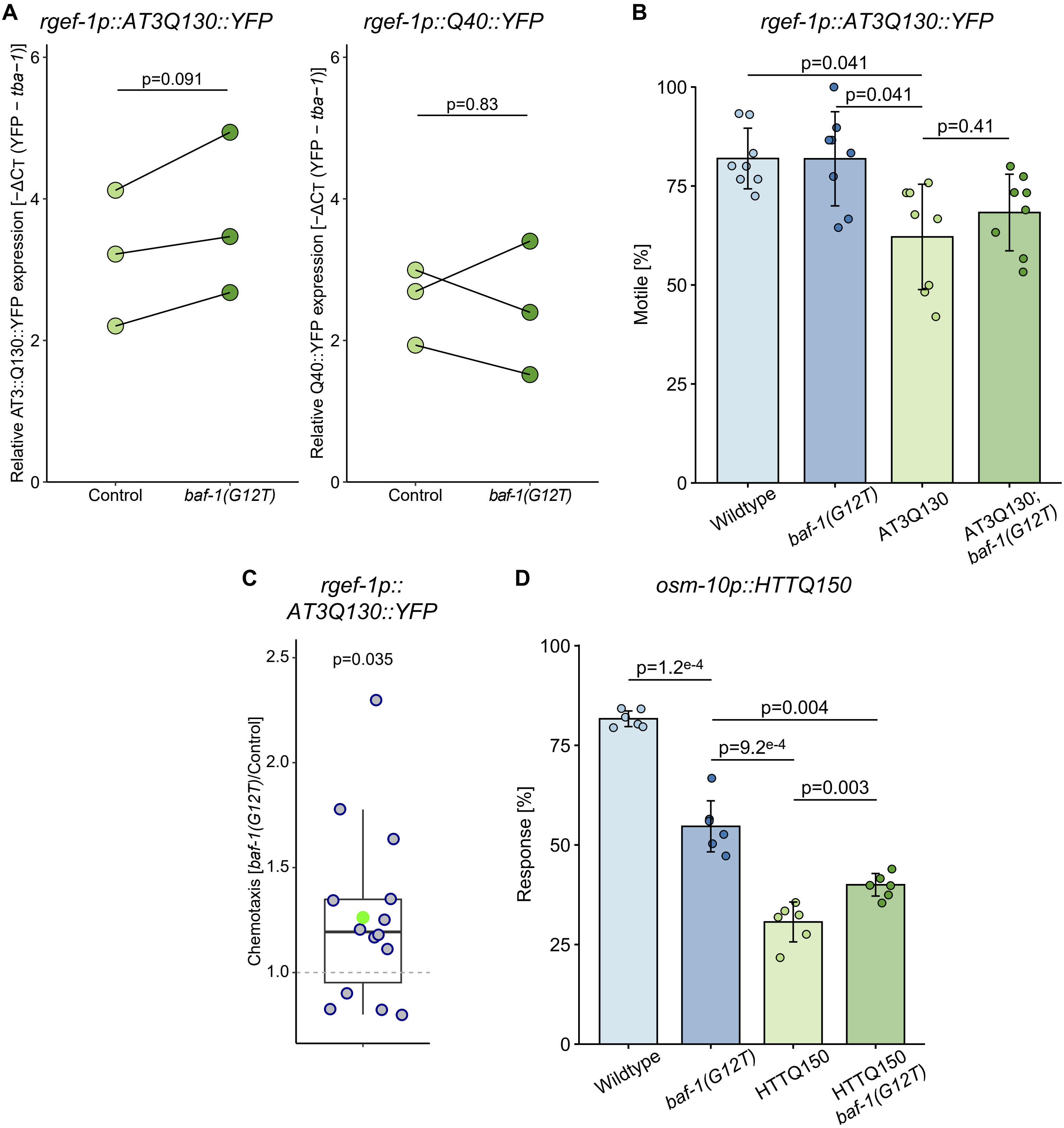


**Fig. S1. *baf-1(G12T)* mitigates motility and behavioral defects.** (**A**) Expression of *rgef-1p::AT3Q130::YFP* (left) and *rgef-1p::Q40::YFP* (right) transgenes relative to *tba-1* in control and *baf-1(G12T)* animals. (**B**) Percentage of motile animals on day 1 of adulthood. Each dot represents an independent biological replica with 30 worms. Animals were raised at 25°C. (**C**) The chemotaxis index of *baf-1(G12T)* mutants expressing AT3Q130::YFP divided by the chemotaxis index of control hermaphrodites expressing the same transgene. Each grey-blue dot represents an independent experiment based on >10 animals per genotype (average 22 animals). The median and mean are shown as a thick line and a green dot, respectively; box limits are 25th and 75th percentiles; whiskers denote 1.5 times the interquartile range. (**D**) Percentage of animals that responded to a gentle nose touch on day 1 of adulthood. Each dot represents an independent biological replica with ≥10 hermaphrodites. In bar plots, bar height represents mean; error bars represent SD. P-values from two-sided paired (**A**) or unpaired (**B**, **D**) t-tests comparing the means of the two genotypes (**A**, **B**, **D**) or the mean versus $\mu=1$ (**C**).

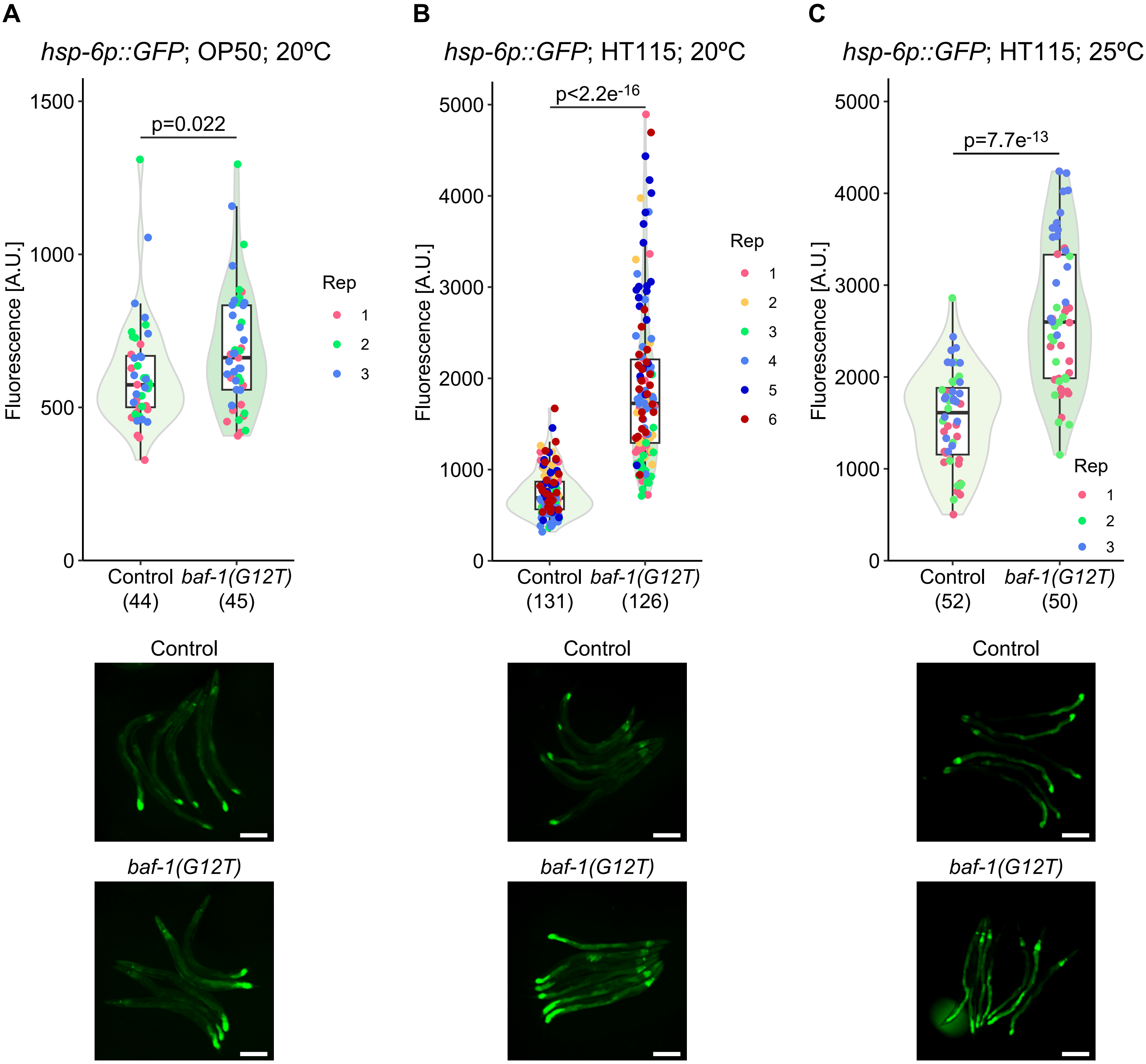



**Fig. S2. The mitochondrial unfolded protein response is activated in *baf-1(G12T)* mutants.** (**A-C**) Fluorescence intensity of GFP expressed from the *hsp-6* promoter on day 1 of adulthood. Worms were raised at 20°C (**A-B**) or 25°C (**C**) on either *E. coli* OP50 (**A**) or *E. coli* HT115 (**B-C**). Each dot represents an individual, color-coded according to independent biological replicates. The median is shown as a thick line; box limits are 25th and 75th percentiles; whiskers denote 1.5 times the interquartile range. The numbers of observed animals are indicated in brackets. P-values from Wilcoxon rank sum test with continuity correction. Representative micrographs are shown below the graphs. Scale bars 200 µm.

**A**

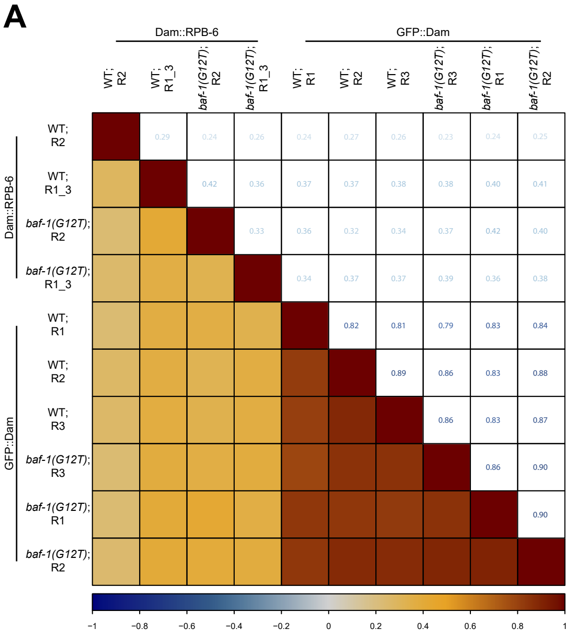


**B**

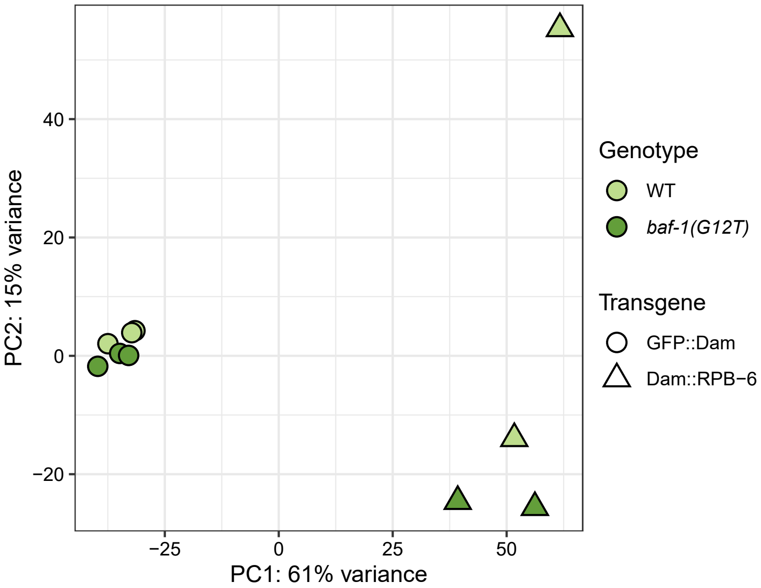


**C**

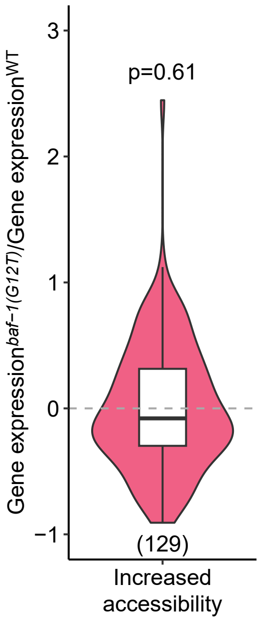


**Fig. S3. Correlation analysis of chromatin accessibility and gene expression.** (**A**) Spearman correlation analysis of raw read numbers per 2 kb bin in individual replicas. Bins with ≤12 reads in any of the six GFP::Dam samples were discarded from this analysis. Samples clustered based on transgene (GFP::Dam vs. Dam::RPB-6) and genotype (WT vs. *baf-1(G12T)*). (**B**) Principal component analysis of regularized log-transformed read numbers per GATC fragment in individual replicas. Fragments with ≤1 read in any of the six GFP::Dam samples were discarded from this analysis. Samples clustered mainly based on transgene (GFP::Dam vs. Dam::RPB-6) and less based on genotype (WT vs. *baf-1(G12T)*). (**C**) Change in gene expression in *baf-1(G12T)* mutants compared to control hermaphrodites plotted for 129 genes identified by RAPID to be expressed in neurons and to have increased accessibility in *baf-1(G12T)* mutants. P-value from two-sided t-test comparing the mean versus $\mu=0$.

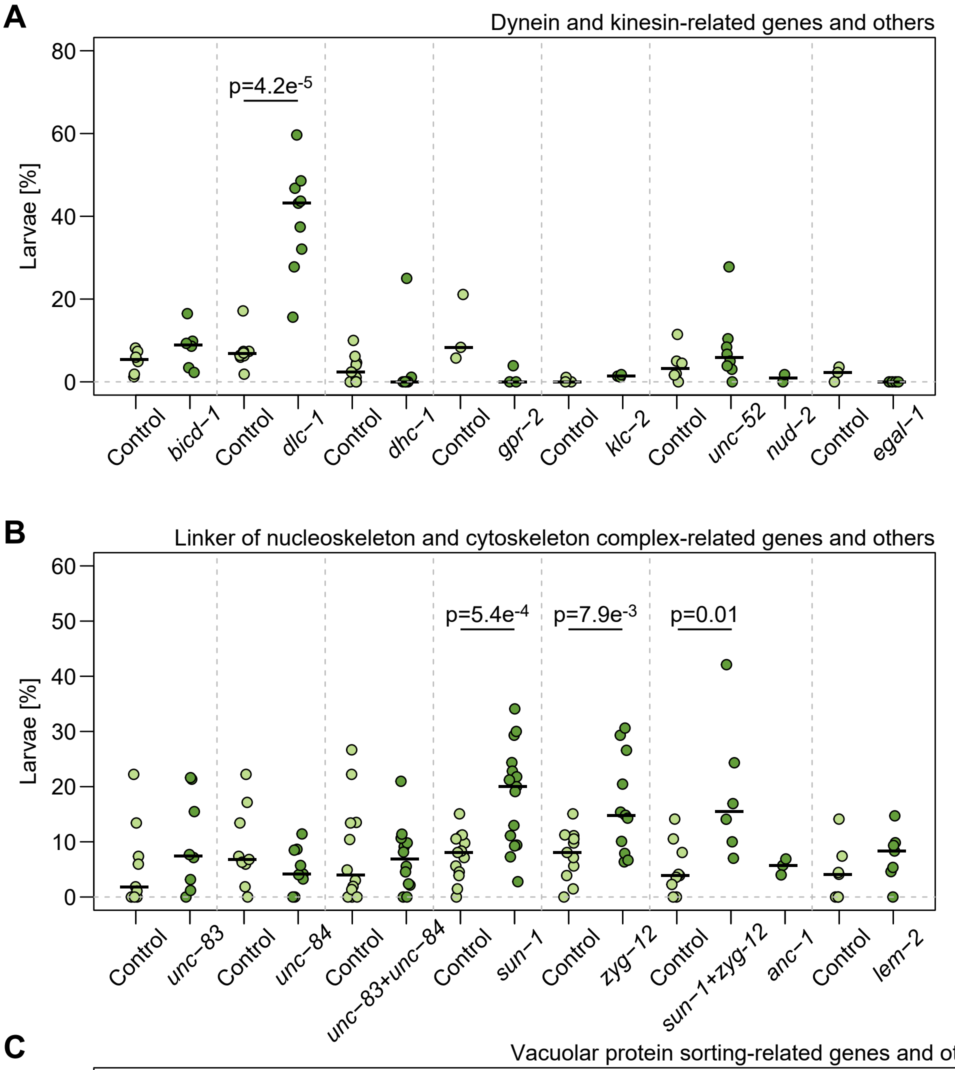


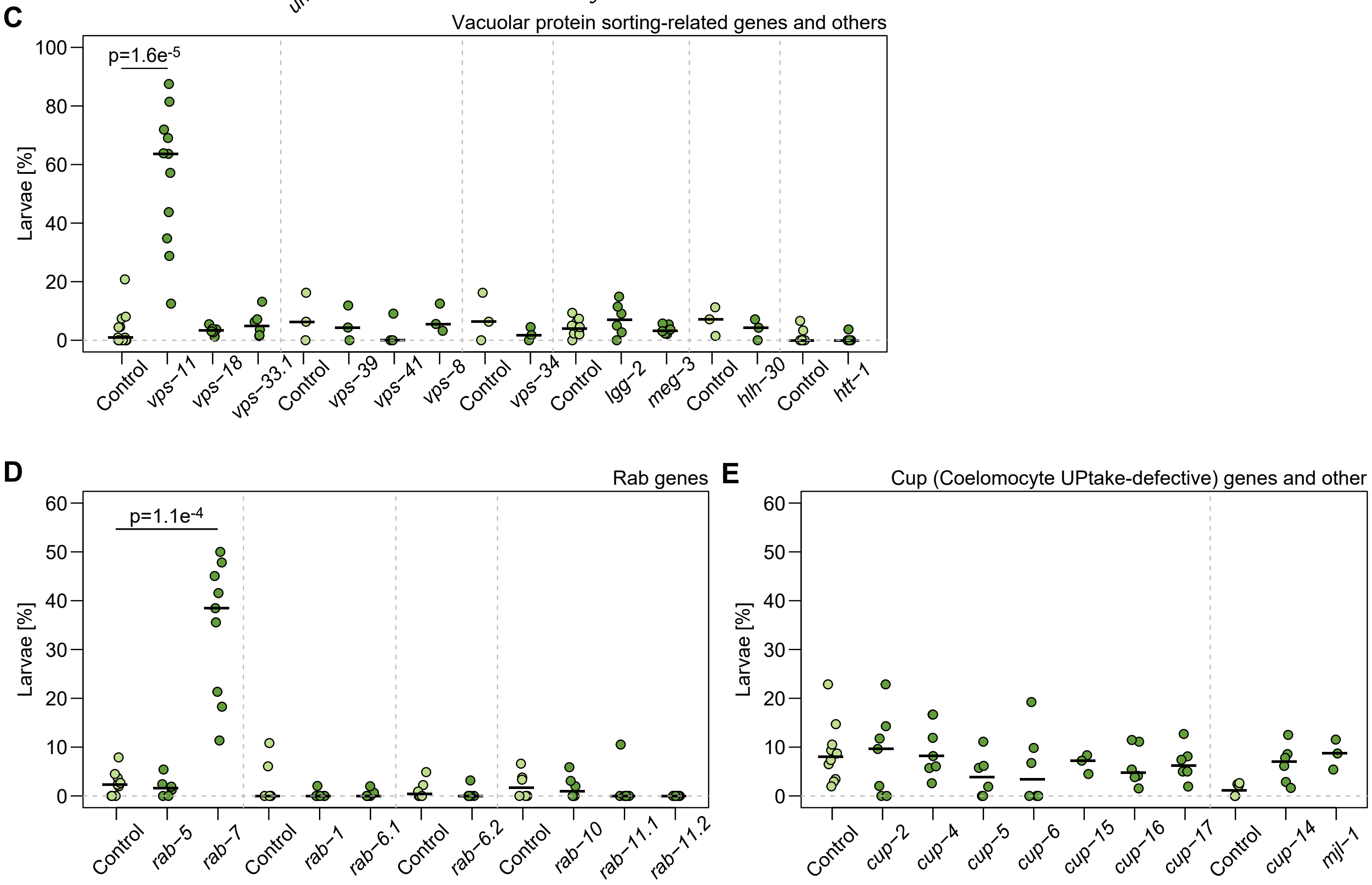


**Fig. S4. Identification of genetic suppressors of *baf-1(G12T)* defects.** Percentage of viable offspring of *gfp::lmn-1; baf-1(G12T)* hermaphrodites fed with either control RNAi bacteria (light green) or RNAi bacteria targeting candidate genes (dark green). Each dot corresponds to an independent RNAi plate inoculated with three adult hermaphrodites. Horizontal lines reflect the medians. Data are organized in separate graphs (**A-E**) based on biological function and gene classes (e.g. LINC complex members (**B**), *rab* genes (**D**), etc.).

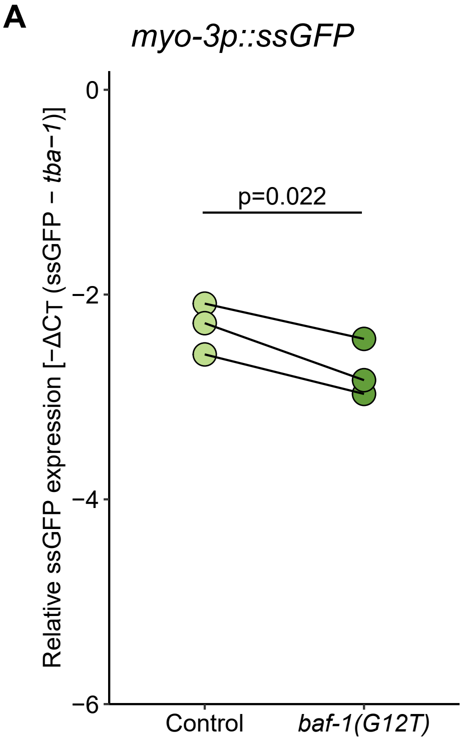


**Fig. S5. Analysis of autophagosomes and autolysosomes in *baf-1(G12T)* mutants.** (**A**) Expression of *myo-3p::ssGFP* transgene relative to *tba-1* in control and *baf-1(G12T)* hermaphrodites. (**B**) Visualization of autophagosomes and autolysosomes in the pharynx and intestine of control and *baf-1(G12T)* hermaphrodites at day 1 of adulthood. mCherry and GFP signals of the dual reporter mCherry::GFP::LGG-1 are displayed in magenta and green, respectively, in the merged imaged. Closed and open arrows indicate autophagosomes and autolysosomes, respectively. Scale bars 10 µm. (**C**) Number of autophagosomes and autolysosomes (left and right graphs, respectively) in the pharynx (left) and intestine (right) of control and *baf-1(G12T)* hermaphrodites at day 1 of adulthood. The median is shown as a thick line; box limits are 25th and 75th percentiles; whiskers denote 1.5 times the interquartile range. Numbers in brackets indicate total observed animals. P-values from two-sided t-tests.

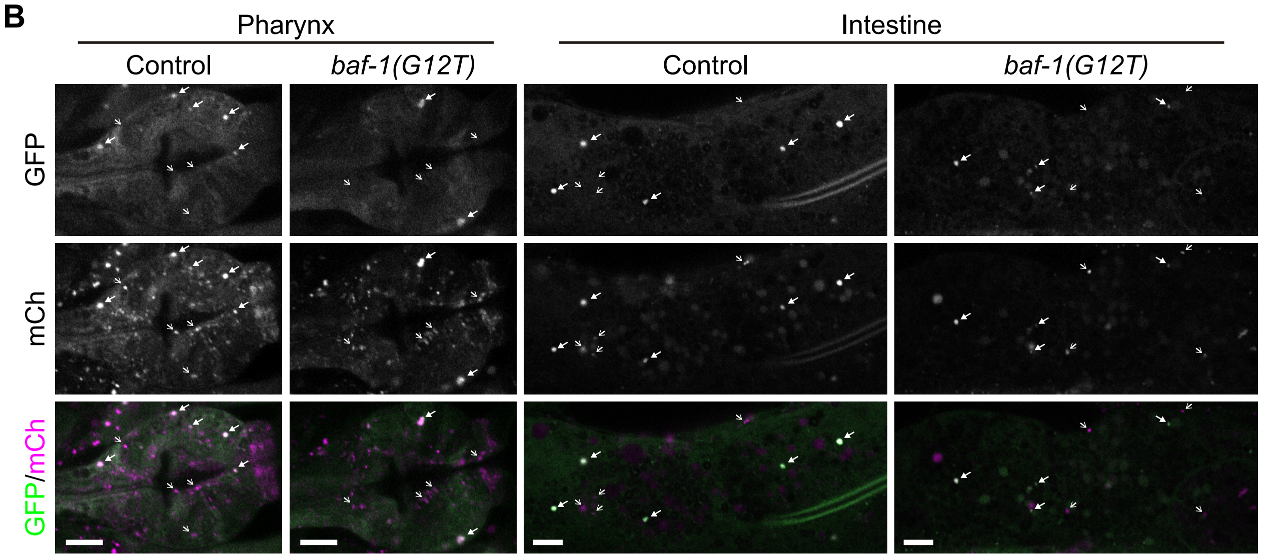


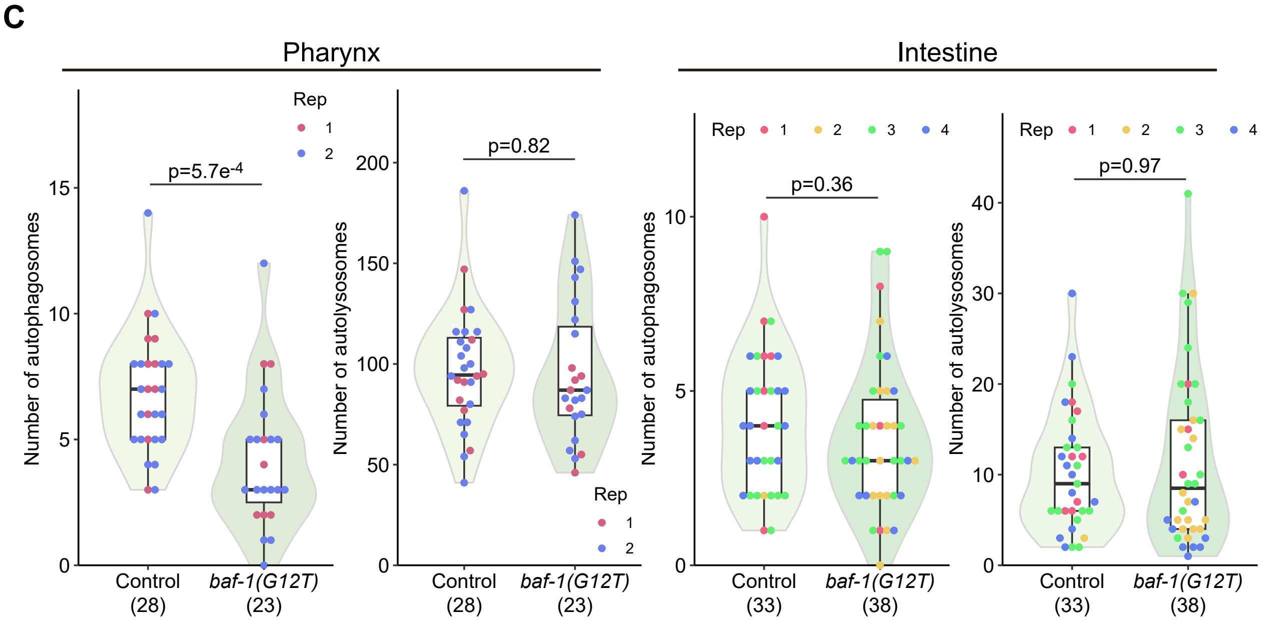

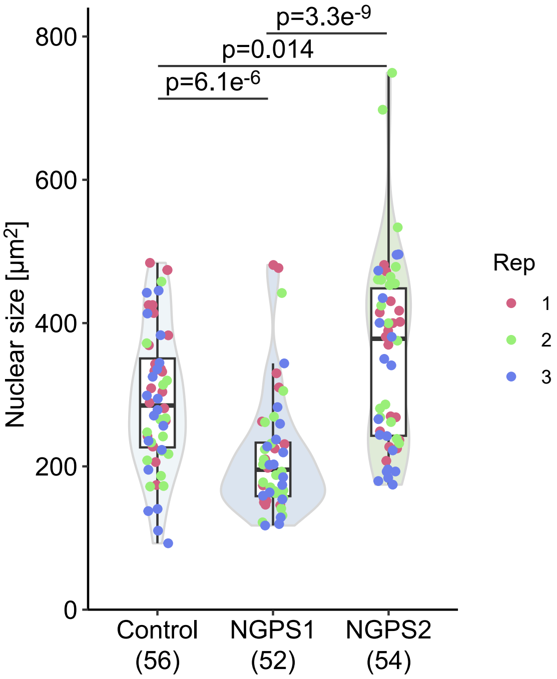


**Fig. S6. Supplementary analysis of NGPS fibroblasts.** Size of nuclei in fibroblasts determined by Hoechst staining and confocal imaging. Each dot corresponds to an individual fibroblast, color-coded to reflect independent replicates.

| Strain | Genotype | Origin |
| --- | --- | --- |
| N2 | Wildtype reference strain | CGC |
| BN808 | *baf-1(bq19[G12T]) III* | (*9*) - CGC |
| BN581 | *baf-1(bq13[mCherry::baf-1]) III* | (*26*) - CGC |
| BN1336 | *yc32[gfp::lmn-1] I/hT2 [bli-4(e937) let-?(q782) qIs48] (I;III); baf-1(bq19[G12T]) III/hT2 [bli-4(e937) let-?(q782) qIs48] (I;III)* | (*9*) |
| BN507 | *bqSi294[pBN154(unc-119(+) hsp16.41p>mCherry::his-58>gfp::his-58)] II; bqSi506[pBN267(unc-119(+) rgef-1p::FLP)] IV* | (*41*) - CGC |
| BN1625 | *bqSi1623[pBN577(unc-119(+) eft-3p>mCherry_mut::his-58>mCherry::GFP::lgg-1)] II; bqSi506[pBN267(unc-119(+) rgef-1p::FLP)] IV* | This study |
| BN1637 | *bqSi1623[pBN577(unc-119(+) eft-3p>mCherry_mut::his-58>mCherry::GFP::lgg-1)] II; baf-1(bq19[G12T]) III; bqSi506[pBN267(unc-119(+) rgef-1p::FLP)] IV* | This study |
| BN531 | *bqSi447[pBN181(unc-119(+) hsp16.41p>mCherry::his-58>gfp::dam)] II; bqSi506[pBN267(unc-119(+) rgef-1p::FLP)] IV* | This study |
| BN1491 | *bqSi1411[pBN537(unc-119(+) hsp16.41p>mCherry::his-58>dam::rpb-6)] II; bqSi506[pBN267(unc-119(+) rgef-1p::FLP)] IV* | This study |
| BN1594 | *bqSi447[pBN181(unc-119(+) hsp16.41p>mCherry::his-58>gfp::dam)] II; baf-1(bq19[G12T]) III; bqSi506[pBN267(unc-119(+) rgef-1p::FLP)] IV* | This study |
| BN1595 | *bqSi1411[pBN537(unc-119(+) hsp16.41p>mCherry::his-58>dam::rpb-6)] II; baf-1(bq19[G12T]) III; bqSi506[pBN267(unc-119(+) rgef-1p::FLP)] IV* | This study |
| AM101 | *rmIs110[rgef-1p::Q40::YFP]* | (*12*) - CGC |
| BN1529 | *baf-1(bq19[G12T]) III; rmIs110[rgef-1p::Q40::YFP]* | This study |
| AM685 | *rmIs263[rgef-1::AT3q130::YFP]* | (*11*) |
| BN1563 | *baf-1(bq19[G12T]) III; rmIs263[rgef-1::AT3q130::YFP]* | This study |
| AM141 | *rmIs133[unc-54p::Q40::YFP]* | (*12*) - CGC |
| BN1596 | *baf-1(bq19[G12T]) III; rmIs133[unc-54p::Q40::YFP]* | This study |
| OG412 | *drIs20[vha-6p::Q44::YFP + rol-6(su1006) + pBluescript II]* | (*14*) - CGC |
| BN1609 | *baf-1(bq19[G12T]) III; drIs20[vha-6p::Q44::YFP + rol-6(su1006) + pBluescript II]* | This study |
| HA659 | *rtIs11[osm-10p::GFP + osm-10p::HtnQ150 + dpy-20(+)] V* | (*15*) - CGC |
| BN1564 | *baf-1(bq19[G12T]) III; rtIs11[osm-10p::GFP + osm-10p::HtnQ150 + dpy-20(+)] V* | This study |
| GLW47 | *hsp-4(utx39[hsp-4::mNG::3xFlag]) II* | CGC |
| BN1407 | *hsp-4(utx39[hsp-4::mNG::3xFlag]) II; baf-1(bq19[G12T]) III* | This study |
| SJ4100 | *zcIs13[hsp-6p::GFP + lin-15(+)] V* | (*24*) - GCG |
| BN1538 | *baf-1(bq19[G12T]) III; zcIs13[hsp-6p::GFP + lin-15(+)] V* | This study |
| GS1912 | *arIs37[pmyo-3::ssGFP] I* | (*38*) - CGC |
| BN1442 | *arIs37[pmyo-3::ssGFP] I; baf-1(G12T) III* | This study |
| RT368 | *pwIs98[YP170::tdimer2 + unc-119(+)]* | (*39*) - CGC |
| BN1597 | *baf-1(bq19[G12T]) III; pwIs98[YP170::tdimer2 + unc-119(+)]* | This study |
| MAH215 | *sqIs11 [lgg-1p::mCherry::GFP::lgg-1 + rol-6]* | (*40*) - CGC |
| BN1556 | *baf-1(bq19[G12T]) III; sqIs11 [lgg-1p::mCherry::GFP::lgg-1 + rol-6]* | This study |

**Table S1. *C. elegans* strains used in this study.**

| Name | Sequence |
| --- | --- |
| B357 | aggatccTTACATGAACTGATCTGCCCACT |
| B495 | gcagatgaagtcggaagattcgct |
| B914 | CTAATACGACTCACTATAGGGCAGCGTGGTCGCGGCCGAGGA |
| B915 | TCCTCGGCCG |
| B1105 | TCAACACTGCCATCGCCGCC |
| B1106 | TCCAAGCGAGACCAGGCTTCAG |
| B1362 | gacctagGCACCTTTGGTCTTTTATTGTC |
| B1363 | ctcctgcaggTGAGCAAAGTGTTTCCCAACTG |
| B1436 | NNNNGTccTCGCGGCCGAGGATC |
| B1437 | NNNNNGTccTCGCGGCCGAGGATC |
| B1438 | NNNNNNGTccTCGCGGCCGAGGATC |
| B1622 | AGAGGGTGAAGGTGATGCAA |
| B1623 | GGGCATGGCACTCTTGAAAA |
| B1668 | accggtagaCCGTCGACCTCGAGAAAAatgGTCTCAAAGGGTGAAG |
| B1669 | GTTCTTCTCCTTTACTCATACTAGTTCTAGAGCGGCCG |
| B1670 | CTAGTATGAGTAAAGGAGAAGAACTTTTCACTG |
| B1671 | CTCCTTGTAAGCCCACTTCATACTAGTTCTAGAGCGGCCGC |
| B1672 | AGTATGAAGTGGGCTTACAAGGAGGAG |
| B1673 | GCGGAGCTTCGCGAtgcGCTAGCTTATTCCTTCTTTTCGACCTCTCC |
| B1690 | acaagctggagtacaactac |
| B1691 | tgttgtggcggatcttgaag |

**Table S2. Primers used in this study.**

| Sample | Dam fusion | *baf-1* | Raw.reads | Cut.reads | Mapped.reads | GATC.reads | Percentage |
|---|---|---|---|---|---|---|---|
| BN531R1 | GFP::Dam | WT | 21638513 | 17822181 | 5884284 | 5869148 | 27.1 |
| BN531R2 | GFP::Dam | WT | 11595509 | 9197454 | 4139594 | 4127457 | 35.6 |
| BN531R3 | GFP::Dam | WT | 10500704 | 8387862 | 3581646 | 3575118 | 34.0 |
| BN1491R1 | Dam::RPB-6 | WT | 44730872 | 38786226 | 1766743 | 1714103 | 3.8 |
| BN1491R2 | Dam::RPB-6 | WT | 34041382 | 28935806 | 2622234 | 2416117 | 7.1 |
| BN1491R3 | Dam::RPB-6 | WT | 19878861 | 16501342 | 1009822 | 954924 | 4.8 |
| BN1594R1 | GFP::Dam | *baf-1(G12T)* | 24713553 | 20074375 | 9146294 | 9133428 | 37.0 |
| BN1594R2 | GFP::Dam | *baf-1(G12T)* | 16295442 | 13080609 | 6276215 | 6253922 | 38.4 |
| BN1594R3 | GFP::Dam | *baf-1(G12T)* | 13602640 | 10886103 | 4243874 | 4234628 | 31.1 |
| BN1595R1 | Dam::RPB-6 | *baf-1(G12T)* | 23003729 | 19529078 | 306989 | 296974 | 1.3 |
| BN1595R2 | Dam::RPB-6 | *baf-1(G12T)* | 42750140 | 36992831 | 4320292 | 4085089 | 9.6 |
| BN1595R3 | Dam::RPB-6 | *baf-1(G12T)* | 22516754 | 18776149 | 580699 | 558144 | 2.5 |
| Merged samples for RAPID | | | | | | | |
| BN531R1+R3 | GFP::Dam | WT | 32139217 | 26210043 | 9465930 | 9444266 | 29.4 |
| BN531R2 | GFP::Dam | WT | 11595509 | 9197454 | 4139594 | 4127457 | 35.6 |
| BN1491R1+R3 | Dam::RPB-6 | WT | 64609733 | 55287568 | 2776565 | 2669027 | 4.1 |
| BN1491R2 | Dam::RPB-6 | WT | 34041382 | 28935806 | 2622234 | 2416117 | 7.1 |
| BN1594R1+R3 | GFP::Dam | *baf-1(G12T)* | 38316193 | 30960478 | 13390168 | 13368056 | 34.9 |
| BN1594R2 | GFP::Dam | *baf-1(G12T)* | 16295442 | 13080609 | 6276215 | 6253922 | 38.4 |
| BN1595R1+R3 | Dam::RPB-6 | *baf-1(G12T)* | 45520483 | 38305227 | 887688 | 855118 | 1.9 |
| BN1595R2 | Dam::RPB-6 | *baf-1(G12T)* | 42750140 | 36992831 | 4320292 | 4085089 | 9.6 |

**Table S3. Read numbers in individual DamID samples obtained in this study.**

**Data S1. (separate file)**

Lists of genes (including 1 kb upstream of transcription start site) that overlap with GATC fragments and 2 kb bins with altered accessibility in *baf-1(G12T)*. Corresponds to Fig. 3B.

**Data S2. (separate file)**

Results obtained from querying WormBase's Enrichment Analysis tool with 634 genes that were more accessible in *baf-1(G12T)*. Corresponds to Fig. 3C.

**Data S3. (separate file)**

Lists of genes deregulated in *baf-1(G12T)*. Corresponds to Fig. 3D.

**Data S4. (separate file)**

Results from querying g:Profiler with genes that are differentially expressed in *baf-1(G12T)*. Corresponds to Fig. 3F.
